# Edge-AI-driven analysis of cognitive test-taking behavior with a wearable stress monitoring platform

**DOI:** 10.64898/2026.12.16.774709

**Authors:** Munia Ferdoushi, Hansini Ramachandran, Aisha Chowdhury, Alexander Nibauer, Tianao Zeng, Preeti Ramesh, Samiha Tasnim, Rachel Kurian, Yasser Khan

## Abstract

Stress during a test can be helpful (eustress) or harmful (distress); however, measuring them in real time remains a challenge. Here, we present a wrist-worn platform that combines real-time stress monitoring with edge-AI classification of test-taking behavior to measure cognitive engagement during a test. Built on the popular Arduino Nicla Sense ME board, the platform can be easily altered and reprogrammed. A custom board adds electrodermal activity (EDA) and photoplethysmography (PPG) sensing, and the Nicla’s inertial sensor captures wrist motion. An on-device neural network identifies three behaviors (idle, mouse use and writing) with 98.2% validation and 92.2% test accuracy in 393.6 kB of flash. This avoids transmitting raw motion data, which reduces latency, conserves energy and preserves privacy. In a pilot study, 13 participants completed arithmetic tasks at two difficulty levels. Both tasks raised skin conductance and pulse rate above rest (tonic EDA by 1.2 and 1.7 µS; pulse rate by about 7 beats per minute). The harder task raised perceived stress, difficulty and mental effort and increased scratch work (mean scratch-work probability 0.38 against 0.02). The platform is a compact, low-cost means of quantifying test-related stress, engagement and mental load, and may aid the design of more effective assessments.

**Table of Contents Entry:** A wrist-worn platform measures cognitive engagement during a test. It records skin conductance and pulse while a 394 kB on-board neural network labels wrist motion as idle, mouse use or writing every 2 s. In arithmetic tasks of two difficulty levels, both tasks raise skin conductance and pulse rate, and the harder task raises perceived stress and scratch work.

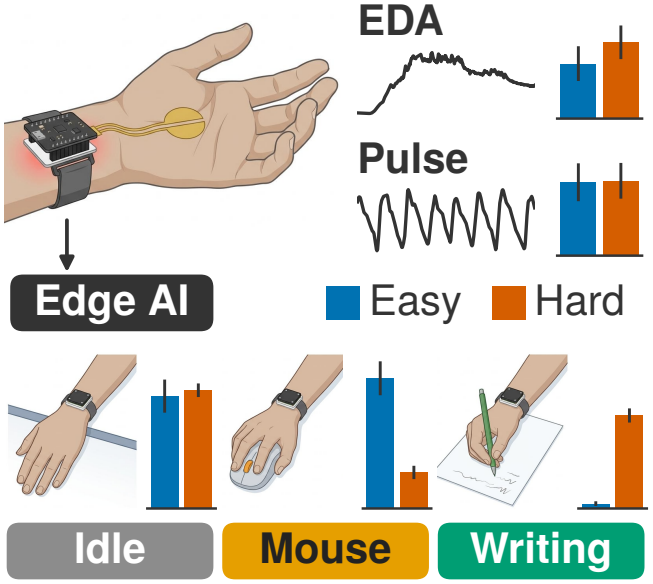

## Introduction

Stress and anxiety-related conditions in academic settings are known to have long-term harmful impacts on individuals ^1^. The inverted U-shaped model of arousal best captures the relationship between stress and academic performance. According to this model, moderate arousal may enhance learning and memory consolidation, whereas excessive arousal can impair cognitive performance ^2^. This distinction between helpful stress (eustress) and harmful stress (distress) is especially important in test-taking environments, where students are evaluated not only on knowledge but also on their responses to time pressure, question difficulty, uncertainty and expectations of success or failure. Challenging questions can induce productive stress that enhances problem-solving skills, but when excessive difficulty or prolonged test duration causes persistent failure, students are more likely to disengage and experience cognitive overload ^3,4^. Physiological stress biomarkers, including heart rate derived from photoplethysmography (PPG) and electrodermal activity (EDA) ^5^, have been shown to predict relative performance outcomes and cognitive engagement ^6–10^. In healthy people at rest, the pulse rate measured by PPG closely follows the heart rate measured by electrocardiography, which makes PPG a practical source of heart-rate measures in a wearable ^11,12^.

How test-takers physically engage with an assessment, whether they work steadily, pause often, rely on scratch work or disengage entirely, can reveal effort, hesitation and cognitive load in ways that traditional assessment methods alone cannot. The rise of generative artificial intelligence (AI) and unproctored digital assessments further necessitates a shift in the evaluation of test-taking performance ^13^, since final scores alone may no longer be sufficient indicators of independent understanding due to the use of AI assistance. Studies have shown that paradata (behavioral indicators derived from the testing process), such as response delay or mouse activity, can help identify compromised test integrity in online or unsupervised testing environments ^14,15^.

Test-taking behavior is valuable not only for evaluating student performance but also for improving the design and efficacy of assessment questions ^16^. In computerized adaptive testing, disengagement and rapid guessing can undermine measurement validity, as fast responses may reflect low effort rather than true ability^17,18^. Behaviors such as idle time, mouse use and writing or scratch-work activity may reflect engagement, uncertainty, strategy or cognitive effort. Mouse dynamics, in particular, serve as a key behavioral marker in computer-based assessments, with studies showing that mouse interaction patterns correlate with exam completion time ^19^. Research on the computer-based mathematics assessments of the Programme for International Student Assessment (PISA) indicates that disengaged responses, identified by response timing and interaction behaviors, are associated with lower scores and that the way they are filtered can bias item difficulty parameters ^18^.

Wearables offer a practical and unobtrusive way to combine physiological monitoring with behavioral context, both of which are essential for understanding student performance and cognitive engagement ^20–25^. Unlike laboratory-based monitoring systems, wearable platforms can continuously record data during natural hand movements, writing, mouse use and problem-solving tasks without substantially interrupting the assessment environment, and research devices that combine EDA, PPG and motion sensing are available ^26–28^. Stress biomarkers, when collected in parallel with movement and task events, can be used to characterize how students respond to varying question demands over time ^7^. This is particularly important for cognitive assessment, as stress and engagement are dynamic; students may alternate between active reasoning, scratch work, hesitation and disengagement within a single test session, and stress is difficult to separate from cognitive load on the basis of physiology alone ^29,30^. Such behaviors can be recognized from body-worn inertial sensors ^31^. Edge devices equipped with AI (edge AI) further strengthen this approach by enabling real-time behavior recognition directly on the wearable device ^32,33^. An edge-AI model classifies behaviors such as idle, mouse interaction and writing directly on the device, avoiding continuous transmission of raw sensor data and thereby reducing latency, conserving energy and preserving student privacy during academic assessments. Local inference also makes the system more suitable for scalable classroom or exam settings, where reliable connectivity and continuous external processing may not be available ^34^. Our group has developed wearable sensors for stress-related signals ^35,36^ and the Mentaid series of tools for wearable research: a modular platform for simultaneous biochemical, biophotonic and bioelectronic sensing ^37^, a declarative firmware framework ^38^ and a phone interface that is composed at run time ^39^.

In this work, we demonstrate a platform that combines wearable physiological sensing with edge-AI-based behavior classification to monitor student stress and activity during cognitive testing (Fig. 1). The platform is built on the popular Arduino Nicla Sense ME board and can therefore be easily altered and reprogrammed. The contributions of this work are (1) a low-cost wearable platform that combines EDA, PPG and an inertial measurement unit (IMU) for cognitive stress monitoring, (2) an edge-AI model for real-time classification of writing, idle and mouse-use behaviors, and (3) a synchronized test-taking experiment relating answering behavior to EDA- and PPG-derived physiological arousal. The system identifies test-taking behaviors, including idle periods, mouse interaction and writing or scratch-work activity, from IMU data, while simultaneously recording physiological signals related to stress and arousal, including EDA and PPG (Fig. 1a,b). By aligning behavioral states with physiological responses and task difficulty, the platform enables a richer understanding of how students interact with test questions, how question difficulty influences stress, and how stress and behavior are interdependent (Fig. 1c,d). Supplementary Video 1 gives a narrated overview of the platform and the study. In a pilot study with 13 participants, both arithmetic tasks raised skin conductance and pulse rate above rest, and the harder task raised perceived stress, difficulty and mental effort and increased scratch work. Ultimately, the platform’s ability to jointly capture physiological stress responses and real-time test-taking behavior opens a path toward assessment research that moves beyond answer correctness to examine question efficacy, cognitive load and how students actually engage under stress.

**Figure 1.**
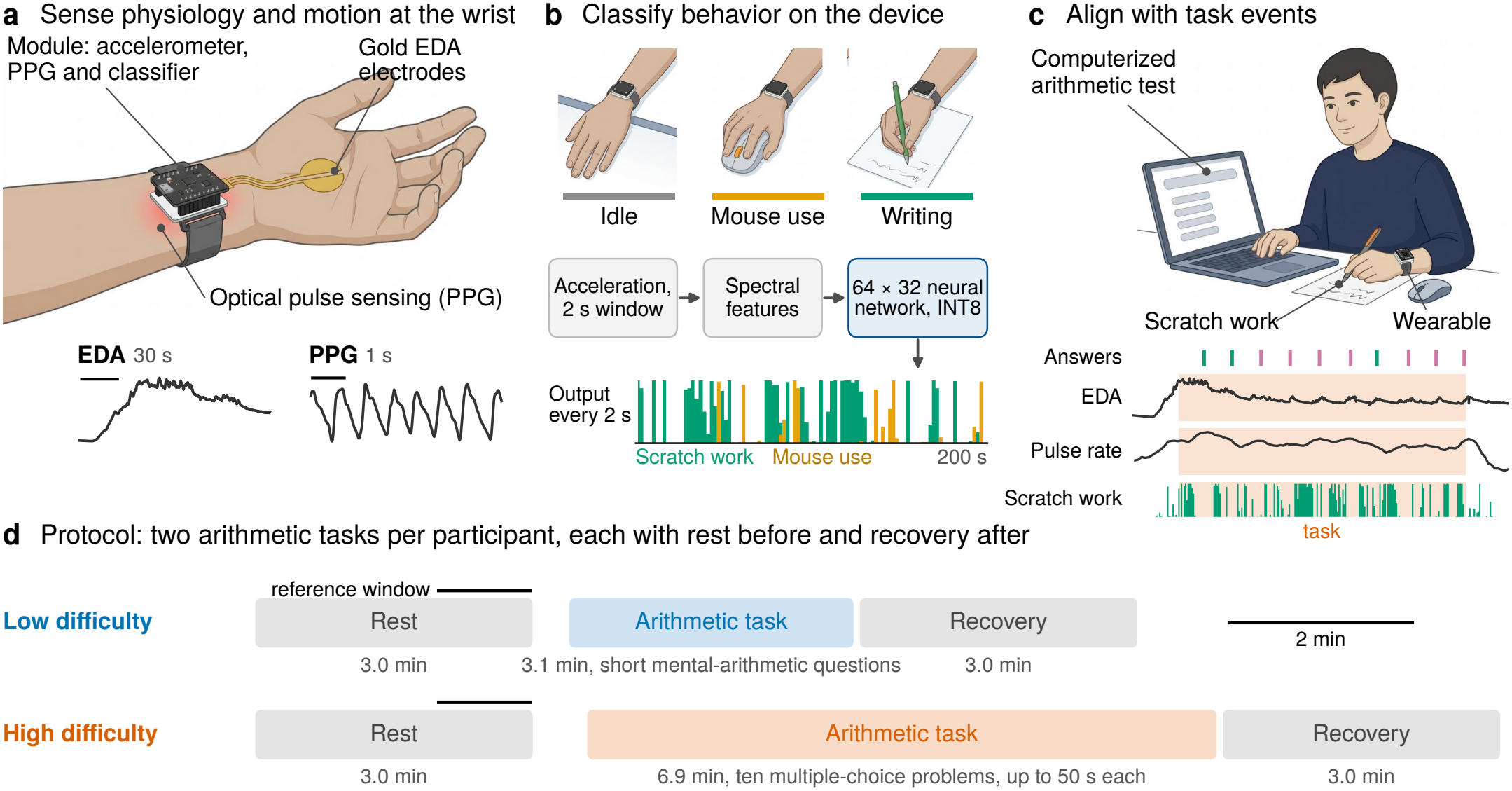
A wrist-worn platform that records physiology and classifies test-taking behavior. **a**, The module records electrodermal activity (EDA) at the palm through gold electrodes on a flexible substrate connected to the board and photoplethysmography (PPG) at the wrist with an optical sensor, and its accelerometer records wrist motion. The traces are measured EDA and PPG excerpts. **b**, A neural network on the device assigns each 2 s window of acceleration to idle, mouse use or writing. The bar chart is a measured 200 s excerpt of the class probabilities for writing, which indicates scratch work, and for mouse use. **c**, During a computerized arithmetic test, the answers logged by the task software are aligned with EDA, pulse rate and the scratch-work probability; data from the high-difficulty task of one participant. **d**, Protocol. Each of the two tasks is preceded by rest and followed by recovery; bar lengths are the cohort median durations, and the black bars mark the resting reference window. The drawings in **a**–**c** are schematic illustrations. INT8, 8-bit integer quantization.

## Results

### Wearable platform

The module has two boards (Fig. 2a,b). A Nicla Sense ME board, 22.86 mm on a side, provides a 64 MHz nRF52832 microcontroller with Bluetooth Low Energy and a BHI260AP inertial measurement unit. It plugs onto a custom two-layer board of 26.8 mm by 35.4 mm that holds the EDA front end and, on the skin side, a MAX30102 optical sensor. The EDA electrodes are either two pads on the skin side of this board or gold electrodes at the palm, which connect to the board through a flat cable. The front ends share one I^2^C bus and the 3.3 V supply of the Nicla board (Fig. 2c). Because the sensing front end and the processor sit on separate boards, either can be revised without the other. The circuit schematic and the board layout are given in Supplementary Figs. S1 and S2.

**Figure 2.**
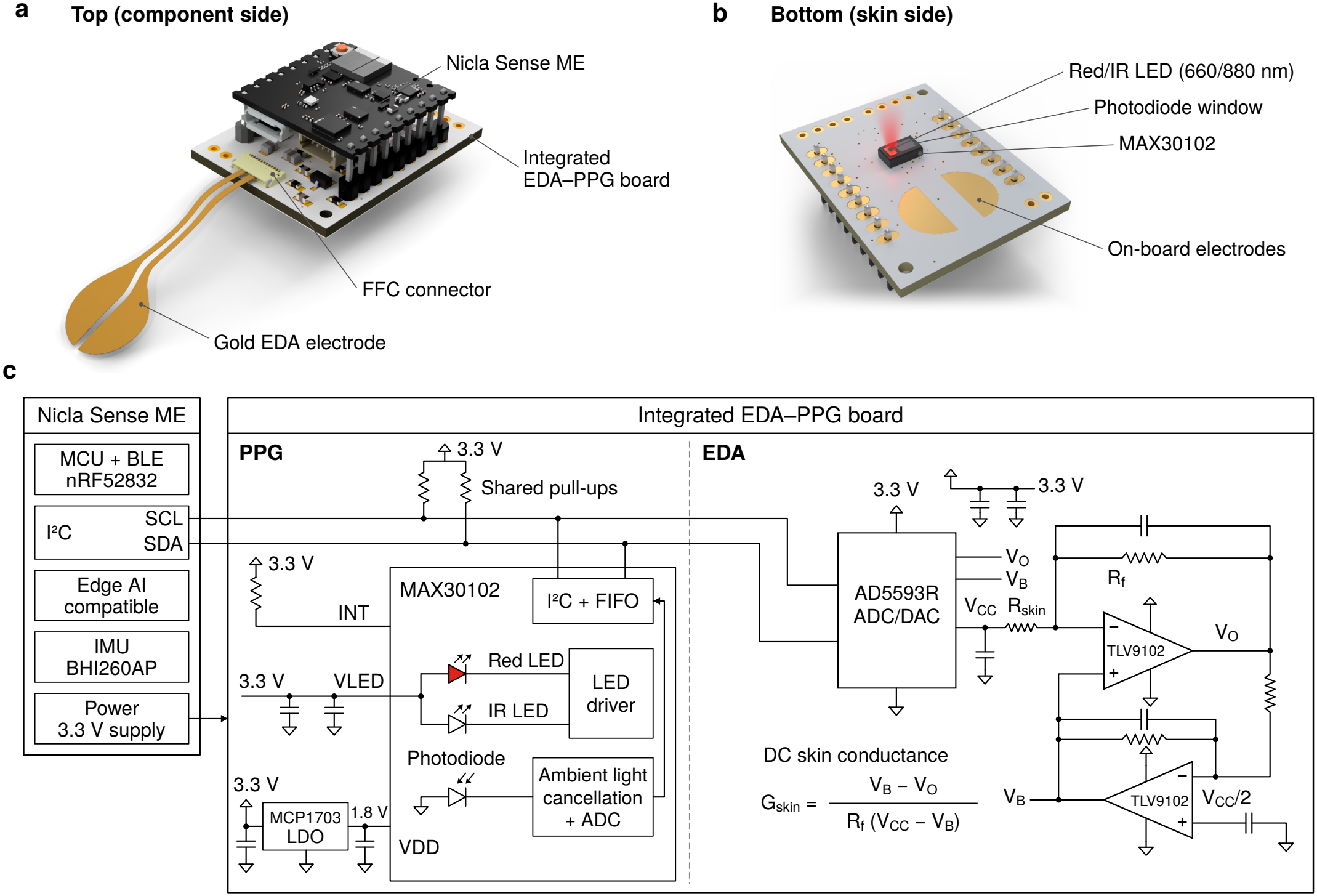
Hardware of the wearable module. **a**, Component side. The Nicla Sense ME board plugs onto the integrated EDA–PPG board, and a flat flexible cable (FFC) connector takes the gold EDA electrode (chromium/gold evaporated on polyimide). **b**, Skin side, with the MAX30102 optical sensor and two on-board electrode pads. **c**, Block schematic. The Nicla Sense ME provides the microcontroller with Bluetooth Low Energy (MCU + BLE), the inertial measurement unit (IMU) and the 3.3 V supply, and reads both front ends over one I^2^C bus. In the EDA front end, an AD5593R converter and a TLV9102 dual operational amplifier convert the skin current into the output voltage *V*_O_; the second amplifier sets the bias voltage *V*_B_ by feedback from the output, as in the design of Poh et al. ^40^, and the skin conductance *G*_skin_ follows from the measured voltages. LDO, low-dropout regulator; ADC, analog-to-digital converter; DAC, digital-to-analog converter; FIFO, first-in first-out buffer.

In the study the module was fixed to the wrist with adhesive, with the optical sensor facing the skin.

The EDA front end follows the design of Poh et al. ^40^. The skin lies between an excitation node at the voltage *V*_CC_ and the inverting input of an operational amplifier, and the skin current flows through the feedback resistor *R*_f_ and sets the output voltage *V*_O_. A second amplifier sets the bias voltage *V*_B_ by feedback from the output, so that the bias follows the skin conductance and the output stays within range. An AD5593R converter generates the excitation and reads the three voltages, and the skin conductance follows as

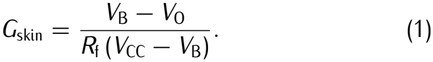

The derivation and the calibration with fixed resistors are given in Supplementary Section S1 and Supplementary Fig. S3. The MAX30102 contains red and infrared light-emitting diodes, a photodiode, ambient-light cancellation and an analog-to-digital converter; we used the infrared channel for pulse detection. The three-axis accelerometer of the inertial measurement unit is the input of the behavior classifier.

During a test, the task software logs every question, every answer and the start and end of each phase, and these events are aligned with the EDA, the PPG and the class probabilities from the module (Fig. 1c).

### Comparison with a reference device

We compared the module with a Shimmer3 GSR+ unit ^27^, which recorded EDA from the palm and PPG from the index finger at 200 Hz. In one participant the two devices were worn on the same hand during both arithmetic tasks, which gave two paired recordings (Fig. 3 and Supplementary Fig. S4). We compared the shape of the EDA signals after standardizing each trace to zero mean and unit variance. In the first recording (569 s), cleaned, tonic and phasic EDA from the two devices correlated at *r* = 0.957, 0.959 and 0.931 (Fig. 3a–c). In the second recording (821 s) the correlations were 0.936, 0.941 and 0.881 (Supplementary Fig. S4).

**Figure 3.**
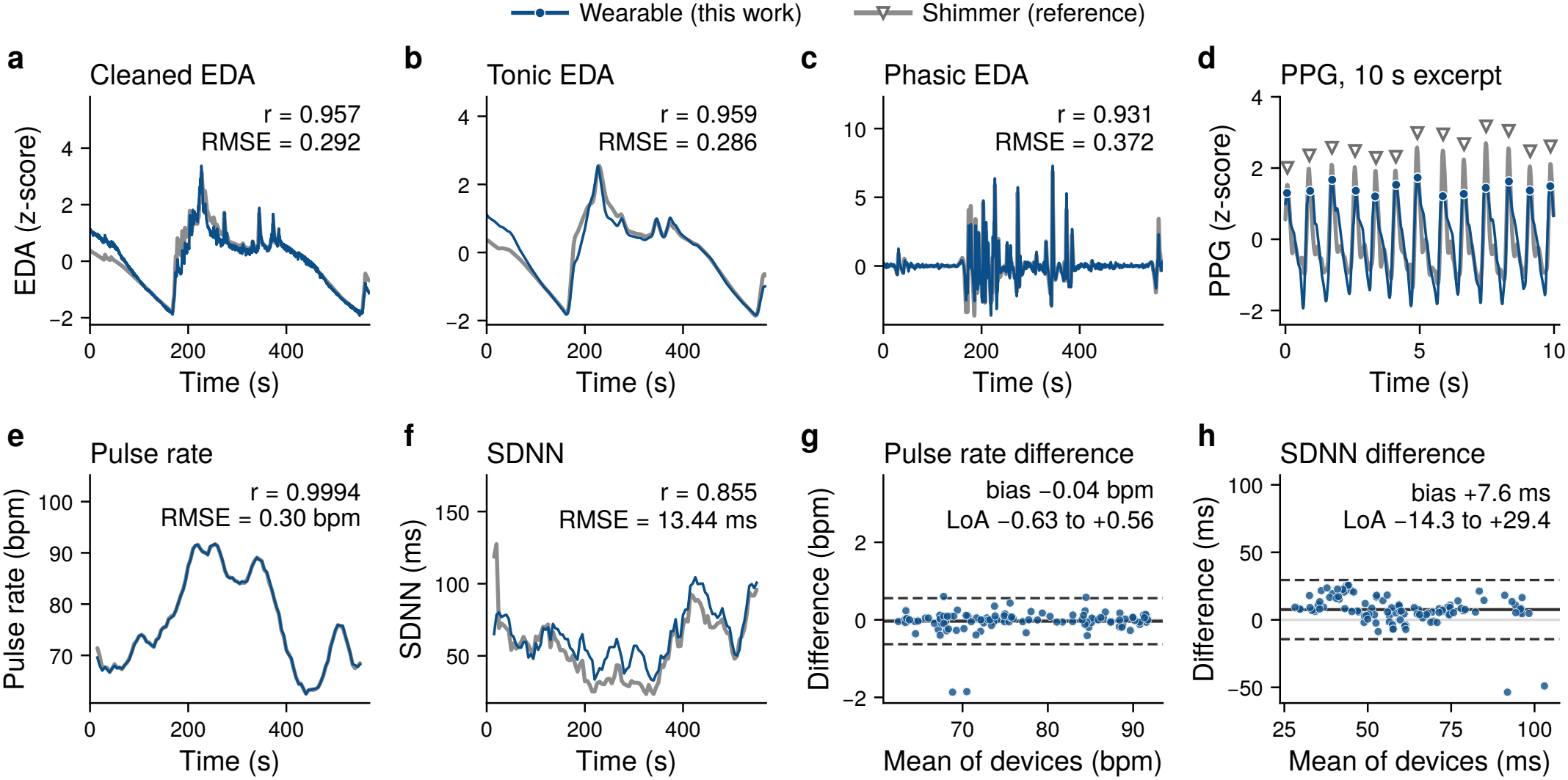
Agreement with a Shimmer reference device in one participant. Both devices were worn on the same hand during the low-difficulty recording of one participant. **a**–**c**, Cleaned EDA (**a**) and its tonic (**b**) and phasic (**c**) components, each standardized per device (*z*-score) over 28,457 paired samples at 50 Hz. **d**, A 10 s excerpt of the PPG waveforms with the detected pulse peaks (circles, wearable; triangles, Shimmer), after a display shift of 0.30 s. **e, f**, Pulse rate (**e**) and the standard deviation of pulse intervals (SDNN; **f**) in 30 s windows stepped by 5 s (*n* = 108 windows). **g, h**, Bland–Altman plots of the same windows for pulse rate (**g**) and SDNN (**h**); differences are wearable minus Shimmer, the solid line is the bias and the dashed lines are the 95% limits of agreement (LoA; bias *±* 1.96 s.d.). *r*, Pearson correlation; RMSE, root-mean-square error, in standardized units for **a**–**c**. The second recording of this participant is shown in Supplementary Fig. S4.

The pulse peaks detected by the two devices lined up beat for beat (Fig. 3d). Pulse rate in 30 s windows agreed closely, with *r* = 0.9994 and a root-mean-square error of 0.30 bpm (beats per minute) over 108 windows (Fig. 3e). A Bland–Altman analysis ^41^ gave a bias of −0.04 bpm and 95% limits of agreement of −0.63 to 0.56 bpm (Fig. 3g). For the standard deviation of pulse intervals (SDNN), *r* was 0.855, with the wearable reading 7.6 ms higher on average and limits of agreement of −14.3 to 29.4 ms (Fig. 3f,h). The second recording gave the same pattern, with a pulse-rate bias of 0.01 bpm (limits −0.34 to 0.36 bpm) and an SDNN bias of 9.5 ms over 159 windows (Supplementary Table S1). In this participant the module at the wrist therefore tracked pulse rate to within 0.7 bpm of the reference at the finger.

### Classifier on the edge

The classifier was built in Edge Impulse ^42^ from wrist acceleration recorded in seven people who did not take part in the study. The data comprise 57 recordings of 9 to 60 s (50 min 56 s in total), of which 47 whole recordings were used for training and 10 for testing (Supplementary Table S5). Acceleration sampled at 20 Hz is cut into 2 s windows, each window is reduced to spectral features, and a network with two fully connected hidden layers assigns the window to idle, mouse use or writing (Fig. 1b). In the feature space, writing forms a cluster of its own, whereas idle and mouse use adjoin, as expected for two behaviors in which the wrist moves little (Fig. 4a). The network has to fit the memory of the microcontroller, so we compared seven sizes of the hidden layers after quantization to 8-bit integers (Fig. 4b and Supplementary Table S3). From 8 and 4 units to 216 and 216 units, test accuracy lay between 89.8% and 92.4%, and flash use rose from 385.3 to 518.6 kB, which is above the 515.1 kB available. We selected the network with 64 and 32 units, the most accurate of the six that fit. It uses 393.6 kB of flash and 40.6 kB of the 62.8 kB of RAM and reaches a test accuracy of 92.2%, against 92.4% for the largest network.

**Figure 4.**
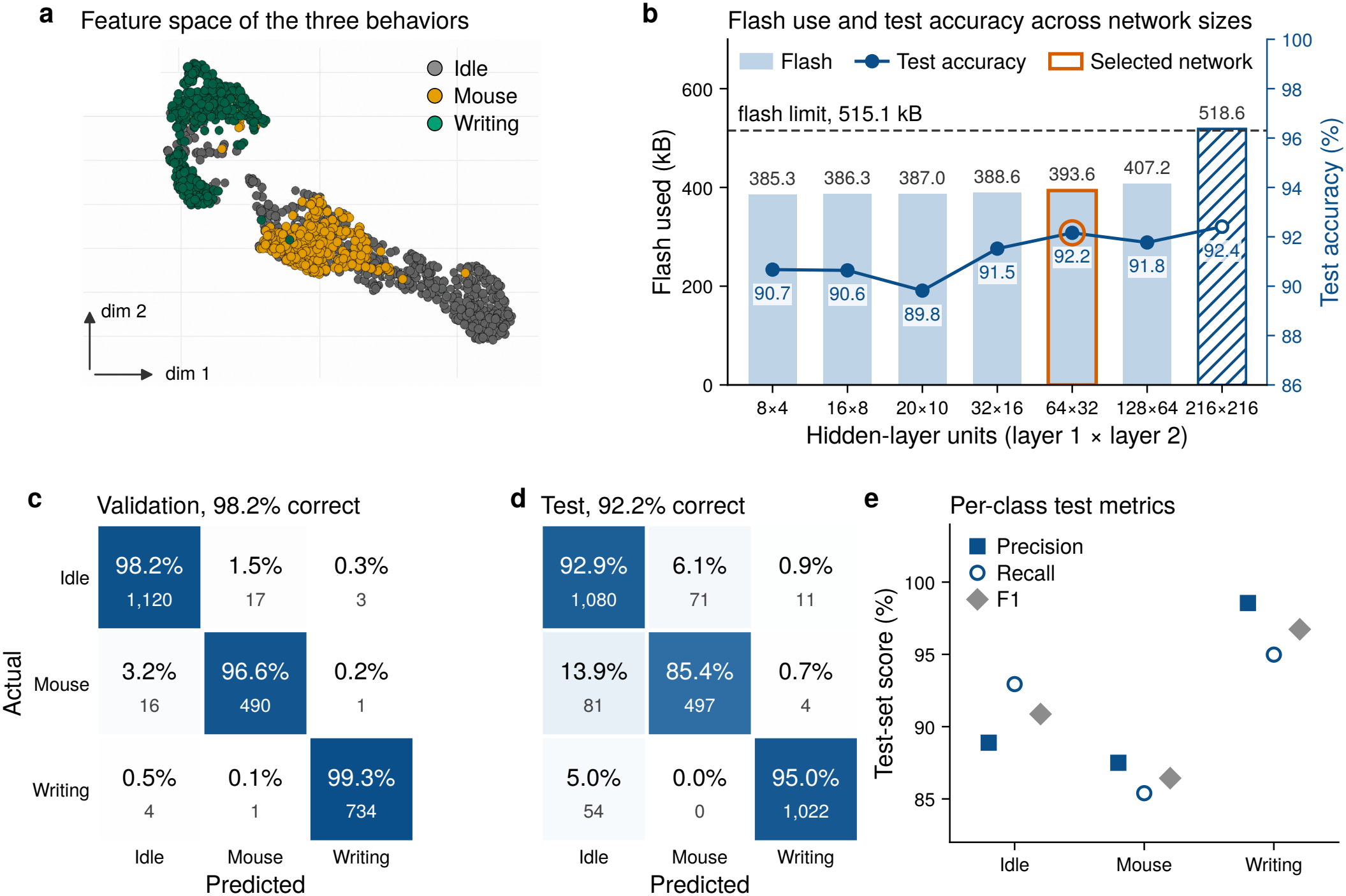
A three-class behavior classifier that fits the microcontroller. **a**, Feature space of the labeled windows for the three behaviors, exported from the Edge Impulse feature explorer and recolored; axes are the first two dimensions of its projection. **b**, Flash use (bars, left axis) and test accuracy (line, right axis) of the 8-bit network for seven sizes of the two hidden layers. The selected network (64 and 32 units, outlined) uses 393.6 kB; the largest network (open symbol, hatched bar) exceeds the flash limit of 515.1 kB (dashed line). **c, d**, Row-normalized confusion matrices of the 8-bit network for the validation windows (**c**; *n* = 2,386) and the test windows (**d**; *n* = 2,820), with window counts below the percentages. **e**, Precision, recall and F1 score per class on the test windows.

The quantized network classified 2,344 of 2,386 validation windows (98.2%) and 2,599 of 2,820 test windows (92.2%) correctly (Fig. 4c,d). On the test windows, writing was the most reliable class, with a recall of 95.0% and a precision of 98.6%. Recall was 92.9% for idle and 85.4% for mouse use, and the macro-averaged F1 score was 91.3% (Fig. 4e and Supplementary Table S2). The largest error was mouse use labeled as idle (81 of 582 mouse windows), followed by idle labeled as mouse use (71 of 1,162). No writing window was labeled as mouse use, and 54 of 1,076 were labeled as idle. An extension to six classes that added keyboard, phone and trackpad use reached 82.3% on 7,856 test windows, with most errors between the trackpad and the mouse or keyboard (Supplementary Figs. S5 and S6 and Supplementary Table S4). The three-class network was deployed on the module, where it makes one inference for each 2 s window and streams the three class probabilities. Edge Impulse estimates 3 to 4 ms of processing per window on this microcontroller.

### Test-taking behavior during the two tasks

Thirteen participants (5 women and 8 men, aged 18 to 39 years) each completed two computerized arithmetic tasks sequentially in one session while wearing the module. Every recording comprised 3 min of rest with closed eyes and relaxing music, the task instructions, the task and 3 min of recovery under the same conditions as the rest (Fig. 1d). The questions of the two tasks were designed for different levels of engagement. The low-difficulty task presented mental-arithmetic questions for 3 min; participants chose one of four options with the mouse, within 10 s or 15 s depending on the level of the question. The high-difficulty task presented ten multistep problems with four options and a limit of 50 s each. Pen and paper were available in both tasks. Together the 26 recordings hold 606 logged questions (Table 1 and Supplementary Fig. S7). In the low-difficulty task, participants worked through 24 to 61 questions with a median time of 3.1 s and got 460 of 476 right. In the high-difficulty task, the median time was 41.1 s, and of the 130 questions 54 were answered correctly, 55 wrongly and 21 not at all before the limit.

**Table 1.** The two arithmetic tasks. Counts are pooled over the 13 participants; performance accuracy, ratings and class probabilities are means over participants (12 participants for the ratings and for the class probabilities). IQR, interquartile range.

|  | **Low difficulty** | **High difficulty** |
|---|---|---|
| Questions logged | 476 | 130 |
| Questions per participant, median (range) | 33 (24 to 61) | 10 (fixed) |
| Time limit per question | 10 s or 15 s | 50 s |
| Correct, wrong, missed (timeout) | 460, 13, 3 | 54, 55, 21 |
| Time to answer, median | 3.1 s | 41.1 s |
| Time to answer, IQR | 2.1 to 4.7 s | 32.7 to 47.1 s |
| Longest time to answer | 15.0 s | 50.0 s |
| Task duration, median | 3.1 min | 6.9 min |
| Performance accuracy | 96.0% | 41.5% |
| Perceived stress (1 to 10) | 2.75 | 5.75 |
| Perceived difficulty (1 to 10) | 2.75 | 7.42 |
| Mental effort (1 to 10) | 2.92 | 6.83 |
| Class probability during the task: idle, mouse use, writing | 0.45, 0.53, 0.02 | 0.48, 0.15, 0.38 |

The recordings of one participant show how the signals unfold (Fig. 5). EDA and pulse rate rose at the start of both tasks. During the low-difficulty task the device reported mouse use throughout and almost no scratch work. During the high-difficulty task it reported scratch work repeatedly from the first question to the last, with little mouse use.

**Figure 5.**
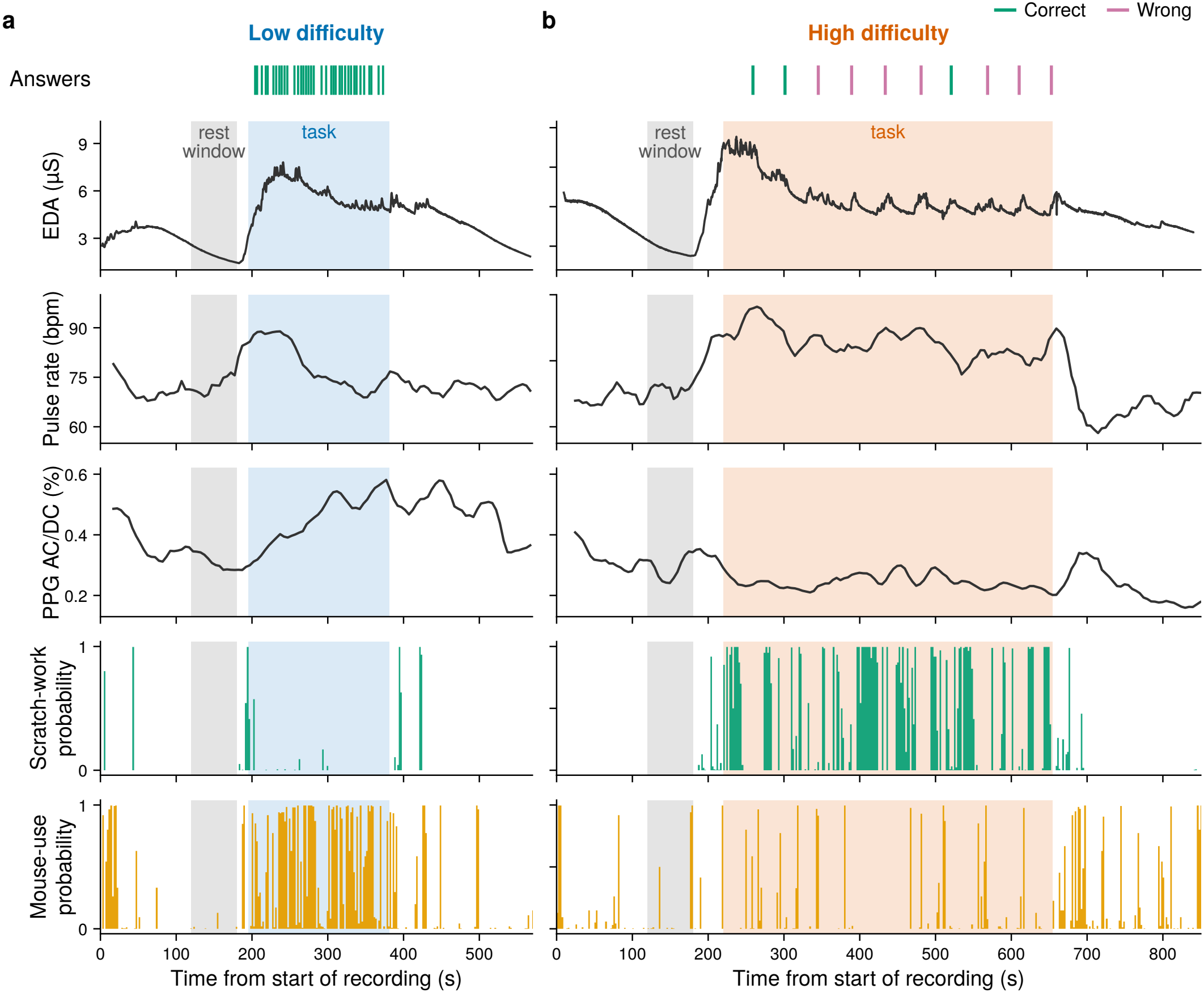
Physiology and behavior of one participant during the two tasks. **a**, Low-difficulty recording. **b**, High-difficulty recording. From top to bottom: the answers logged by the task software (green, correct; pink, wrong), cleaned EDA, pulse rate and the ratio of the pulsatile to the non-pulsatile PPG amplitude (AC/DC) in 30 s windows stepped by 5 s, and the scratch-work and mouse-use probabilities reported by the device (class probabilities of writing and of mouse use). Gray shading marks the resting reference window (120 to 180 s after the start of rest), and blue or orange shading marks the task. This participant answered all 37 low-difficulty questions and 3 of the 10 high-difficulty questions correctly.

The cohort showed the same pattern (Fig. 6a–e). From the low-difficulty to the high-difficulty task, perceived stress rose from 2.75 to 5.75 on a scale of 1 to 10 (mean difference 3.00; 95% confidence interval 1.83 to 4.25; *n* = 12; *P* = 0.002), perceived difficulty from 2.75 to 7.42 (difference 4.67; 3.42 to 5.92; *n* = 12) and mental effort from 2.92 to 6.83 (difference 3.92; 2.92 to 4.92; *n* = 12). Performance accuracy, the share of questions answered correctly, was 96.0% in the low-difficulty task and 41.5% in the high-difficulty task (difference −54.5 percentage points; −65.9 to −41.6; *n* = 13). The mean scratch-work probability, that is, the class probability of writing reported by the device, rose from 0.017 to 0.379 (difference 0.362; 0.311 to 0.415; *n* = 12), and it rose in every one of the 12 participants. For difficulty, effort, performance accuracy and scratch work, the two-sided exact Wilcoxon signed-rank test gave *P* = 0.00049 and an adjusted *P* of 0.0015 after Benjamini–Hochberg correction over the 12 endpoints of the analysis. Pen and paper were at hand in both tasks, yet participants turned to scratch work when the problems demanded longer calculations. Scratch work is therefore more than writing: it is a behavioral sign of engagement with the harder problems and a measure of how a problem set draws the test-taker into working it out.

**Figure 6.**
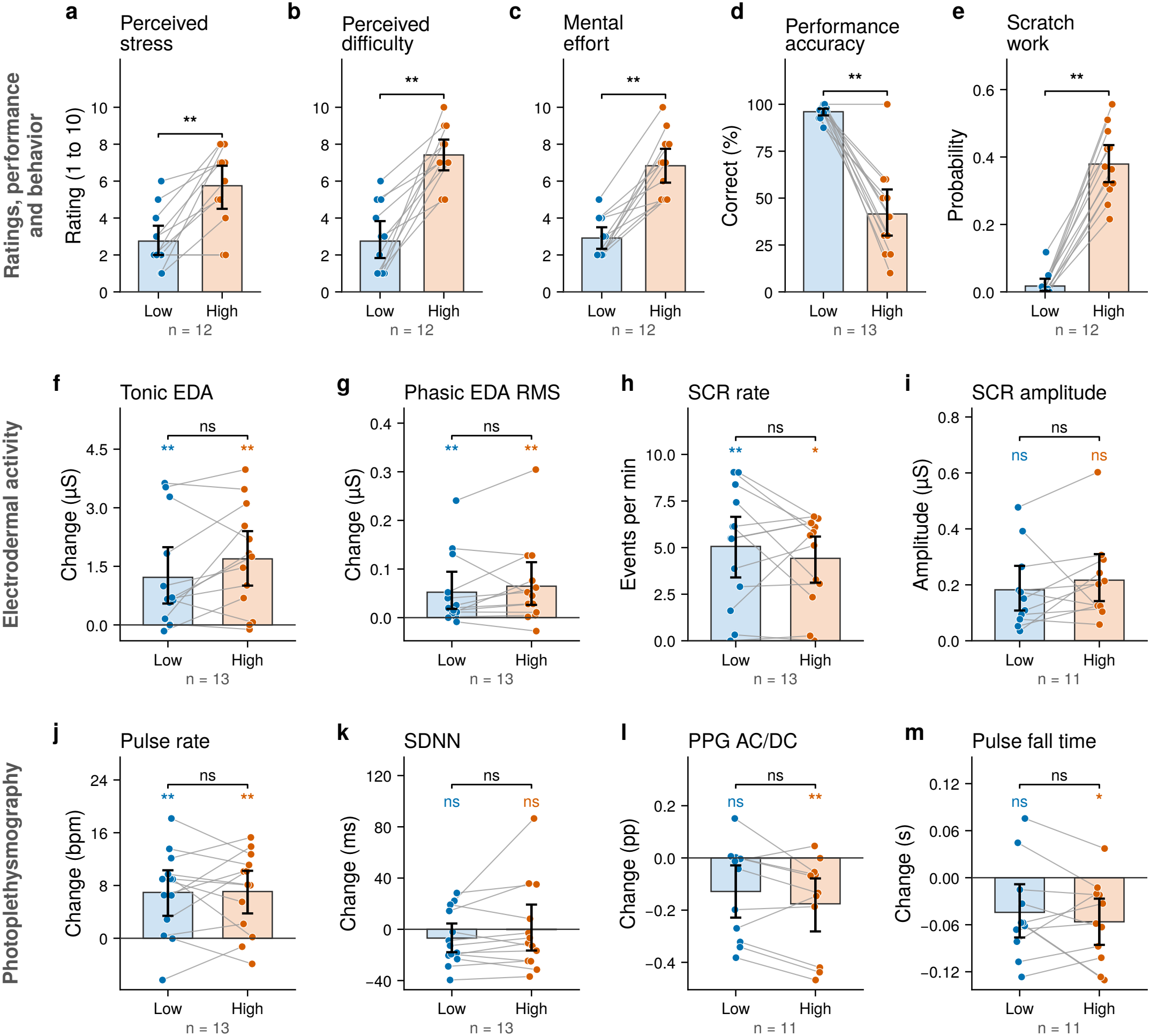
Paired comparison of the low-difficulty and high-difficulty tasks. Bars are means over participants, error bars are 95% bootstrap confidence intervals, each dot is one participant and gray lines join the two tasks of a participant. **a**–**e**, Ratings, performance and behavior: perceived stress (**a**), perceived difficulty (**b**), mental effort (**c**), performance accuracy (**d**) and the scratch-work probability during the task (**e). f**–**i**, EDA: change in tonic EDA (**f**) and in the root mean square (RMS) of phasic EDA (**g**) from the resting reference, rate of skin conductance responses (SCRs; **h**) and median SCR amplitude (**i**) during the task. **j**–**m**, PPG: change from the resting reference in pulse rate (**j**), SDNN (**k**), AC/DC in percentage points (pp; **l**) and pulse fall time (**m**). Brackets compare the two tasks, and the colored marks above the bars in **f**–**m** compare each task with the resting reference (two-sided exact Wilcoxon signed-rank tests with Benjamini–Hochberg correction; the stress rating was tested separately). ^*\**^*P <* 0.05; ^*\*\**^*P <* 0.01; ns, not significant; *n*, number of participants with both values (7 for the comparison with rest in **i**).

The composition of behavior changed with the phase of the recording (Fig. 7a). At rest the mean probability of idle was 0.93 and 0.92. During the low-difficulty task the mean probabilities were 0.53 for mouse use, 0.45 for idle and 0.02 for scratch work. During the high-difficulty task they were 0.38 for scratch work, 0.15 for mouse use and 0.48 for idle, and the probability of mouse use was lower than in the low-difficulty task in all 12 participants. In recovery the hand returned to idle (0.87 and 0.82). The cohort time courses show that the scratch-work probability stayed high for the whole of the high-difficulty task and fell within seconds of its end (Supplementary Fig. S8 and Supplementary Table S7).

**Figure 7.**
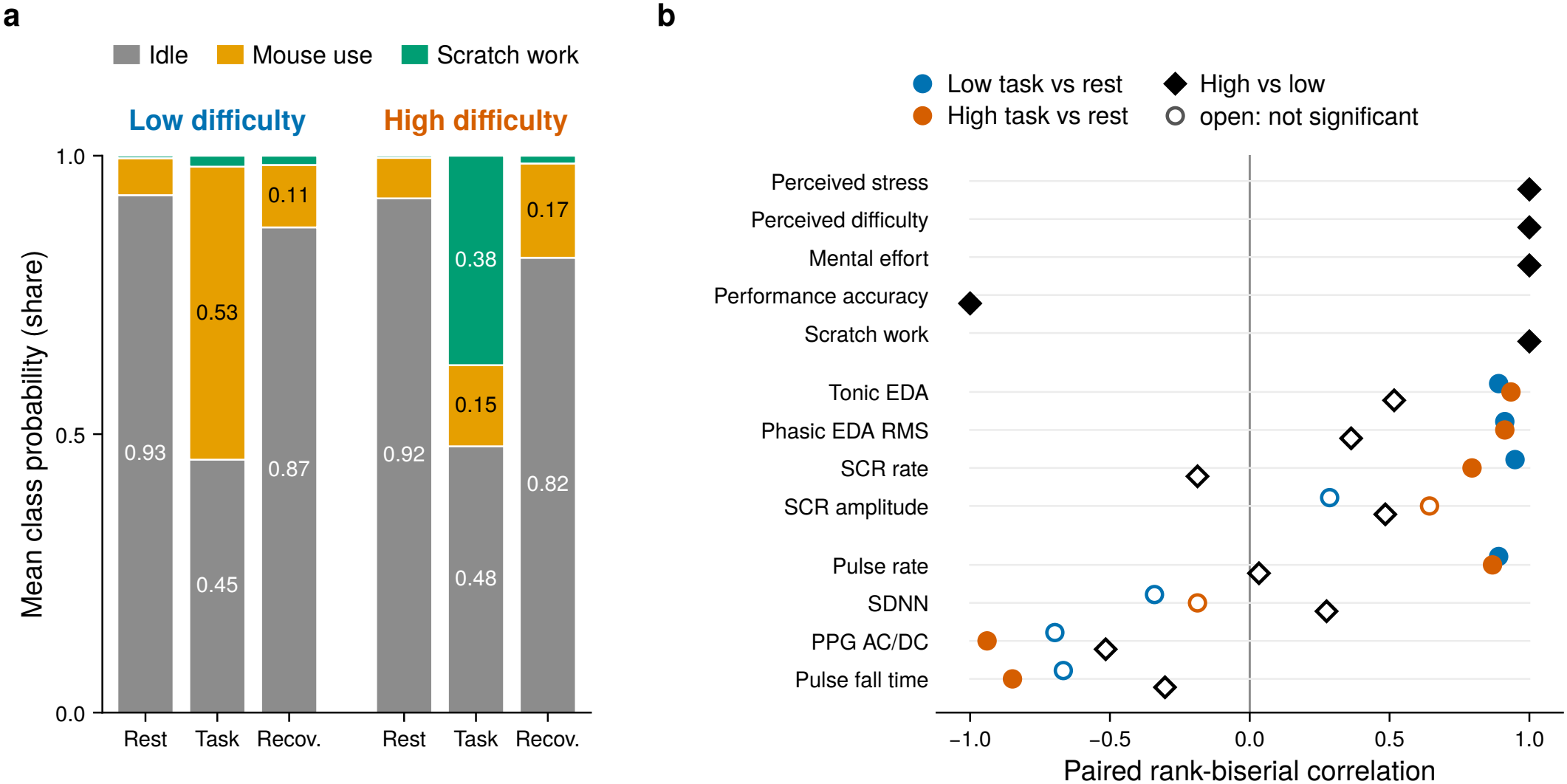
Behavior by phase and effect sizes of the comparisons. **a**, Mean class probabilities for idle, mouse use and scratch work (writing) in the rest, task and recovery (Recov.) phases of the two recordings, averaged over 12 participants (Supplementary Table S7). **b**, Paired rank-biserial correlation for each endpoint and contrast: task against the resting reference for the low-difficulty task (blue circles) and the high-difficulty task (orange circles), and high against low difficulty (black diamonds). A value of +1 or −1 means that every participant changed in the same direction. Filled symbols, adjusted *P <* 0.05; open symbols, not significant.

### Physiological responses to the tasks

Relative to the resting reference, physiology changed in both tasks (Fig. 6f–m, Fig. 7b and Supplementary Table S9). Tonic EDA, which averaged 2.65 µS at rest, rose by 1.22 µS in the low-difficulty task and by 1.69 µS in the high-difficulty task (adjusted *P* = 0.0065 for both; *n* = 13). The root mean square of phasic EDA rose by 0.052 and 0.065 µS (adjusted *P* = 0.0065 for both), and the rate of skin conductance responses (SCRs) rose from 1.7 per minute by 3.4 and 2.7 per minute (adjusted *P* = 0.0065 and 0.020). Pulse rate rose from 74.0 bpm by 7.0 and 7.1 bpm (adjusted *P* = 0.0065 and 0.0068). The pulse waveform changed as well. In the high-difficulty task the ratio of the pulsatile to the non-pulsatile PPG amplitude (AC/DC) fell by 0.18 percentage points from 0.54% (adjusted *P* = 0.0067; *n* = 11), the change expected for peripheral vasoconstriction ^12^, and the pulse fall time shortened by 0.056 s (adjusted *P* = 0.017; *n* = 11); the corresponding changes in the low-difficulty task had the same sign (adjusted *P* = 0.061 and 0.072).

Between the tasks, the mean rise in tonic EDA was larger in the high-difficulty task (1.69 against 1.22 µS; difference 0.47 µS; 95% confidence interval 0.02 to 0.96), and tonic EDA was higher in 9 of 13 participants. This difference and those of the other physiological measures were not significant after correction (adjusted *P* from 0.26 to 0.95; Fig. 6f–m and Supplementary Table S8), with paired rank-biserial correlations between −0.52 and +0.52, against *±*1 for the ratings, performance accuracy and scratch work (Fig. 7b). Both tasks thus drew a clear physiological response, and the ratings, the performance and the scratch work marked the difference between them. The cohort time courses of the PPG measures are given in Supplementary Figs. S14 and S15.

The number of questions attempted in the low-difficulty task, which had a fixed time limit, also related to physiology and behavior. Participants who submitted more answers in the three minutes had a lower pulse rate during the task (*r* = −0.67; *P* = 0.011; *n* = 13) and a higher mouse-use probability (*r* = 0.68; *P* = 0.016; *n* = 12; Supplementary Fig. S17 and Supplementary Table S14). These correlations are exploratory and unadjusted.

### Physiological changes around each answer

Because every answer is logged, the recordings can also be read question by question (Fig. 8). Phasic EDA showed transients throughout both tasks (Fig. 8a,b). For the high-difficulty task we averaged the signals around the moment of submission or timeout, relative to the last 10 s before it (Fig. 8c–f). In the first 5 s after the answer, tonic EDA rose by 0.10 µS after correct answers and by 0.14 µS after wrong or missed ones, the SCR rate rose by 2.1 and 1.3 per minute, and pulse rate fell by 0.6 and 2.7 bpm. After wrong or missed answers, tonic EDA then stayed above its level before the answer for the following 15 s (0.14, 0.16 and 0.11 µS in the three bins), whereas after correct answers it returned to that level within 10 to 15 s (0.10, 0.10 and 0.01 µS). Phasic EDA showed the same contrast: from 5 s after a correct answer its RMS fell below the level before the answer (−0.02 to −0.05 µS), and after a wrong or missed answer it stayed near that level (0.01 to −0.01 µS). On average, electrodermal arousal thus persisted longer after an answer that was wrong or missed.

**Figure 8.**
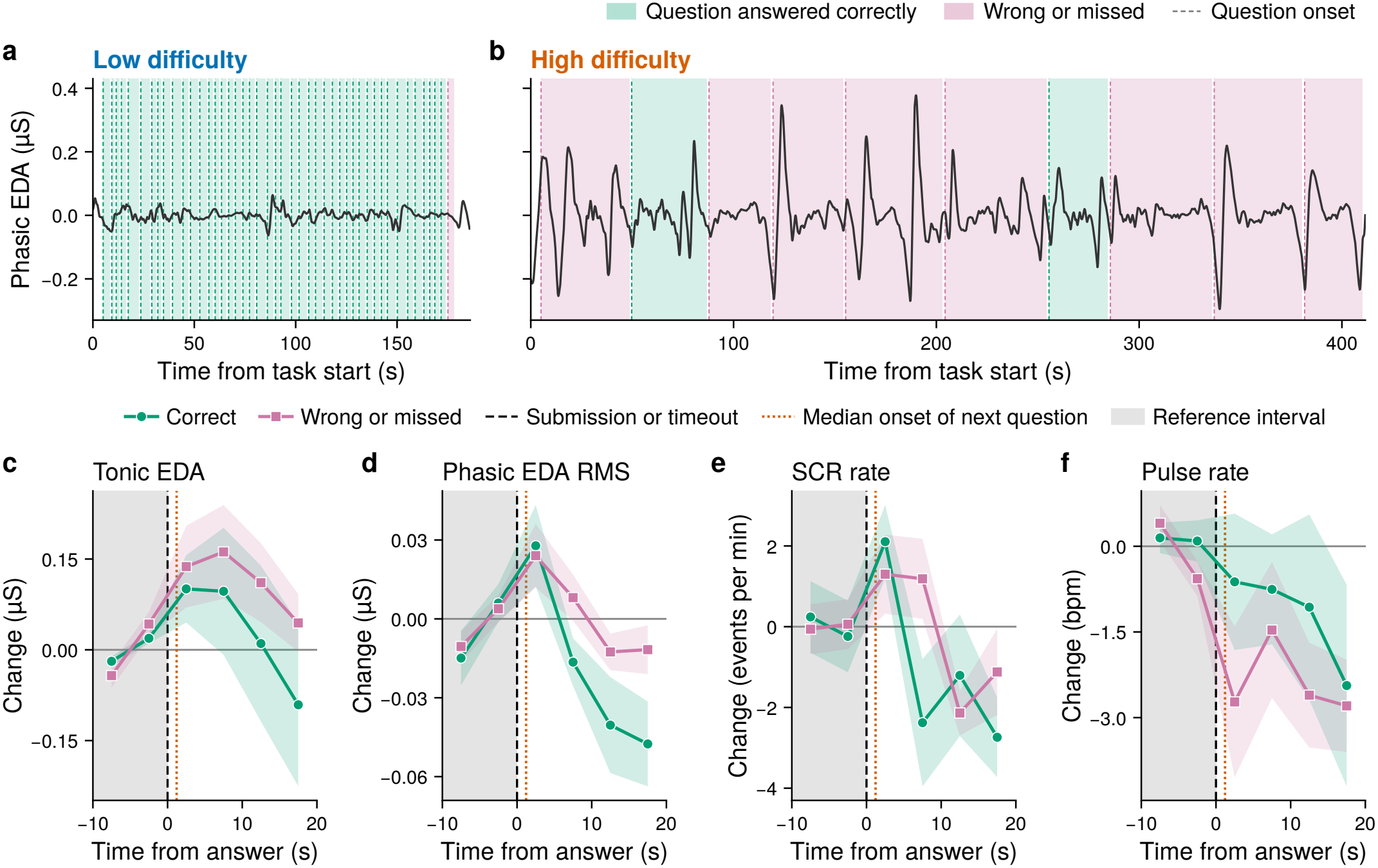
Physiology around each answer. **a, b,** Phasic EDA of one participant during the low-difficulty task (**a**) and the high-difficulty task (**b**). Shading marks questions that were answered correctly (green) or that were answered wrongly or missed (pink), and dotted lines mark the onset of each question. **c**–**f**, High-difficulty task: change in tonic EDA (**c**), phasic EDA RMS (**d**), SCR rate (**e**) and pulse rate (**f**) in 5 s bins around submission or timeout (0 s, dashed line), relative to the last 10 s before it (gray). Lines are means over 12 participants and bands are *±*1 s.e.m.; 52 correct and 75 wrong or missed questions contribute. The dotted orange line marks the median onset of the next question, 1.2 s after the answer.

## Discussion

The platform delivers a synchronized record of physiological stress signals, test-taking behavior and task outcomes. For every 2 s of a test it reports what the hand is doing, together with skin conductance and pulse, and the task log ties both to the individual questions. In this pilot study the harder task raised perceived stress, perceived difficulty and mental effort, lowered performance accuracy and increased scratch work. The scratch-work probability rose from 0.02 to 0.38 and the mouse-use probability fell from 0.53 to 0.15, in each of the 12 participants with behavior data, with the same consistency as the change in performance and in the ratings. The rise in scratch work reflects how the participants chose to engage with the harder problems. A classifier at the wrist registered this engagement during the test and tied it to the question being answered.

The physiological signals showed the arousal that accompanies active test-taking. Tonic and phasic EDA, SCR rate and pulse rate rose in both tasks relative to rest, in 11 or 12 of 13 participants, and in the high-difficulty task the relative pulse amplitude (AC/DC) fell, as expected for vasoconstriction. The mean rise in tonic EDA was larger in the harder task, and after wrong or missed answers tonic and phasic EDA stayed higher for longer than after correct ones. EDA accompanies several processes that a test engages, among them orienting and mental effort^29,43^, so its interpretation gains from the activity and the task context that the behavior labels and the task log supply. Read together, the signals describe a session in terms that a score cannot: when a student started to write, how long the student stayed idle, and how the nervous system responded during the same seconds.

These measures have direct uses in assessment research. An assessment can be difficult because of the calculations it requires, the time available or the strategy of the test-taker. The share of a question spent on scratch work, the delay before the hand starts to write and the time spent idle are process measures of the kind that assessment research already draws from response times and mouse activity ^17–19^, and here they come from the wrist, with no camera and no screen recording. Combined with EDA and pulse rate, they offer a way to study how the design and pacing of questions shape engagement and load. Because the classifier runs on the microcontroller, the behavior stream leaves the device as three probabilities every 2 s, and the raw motion data do not have to be transmitted, which preserves the privacy of the student and suits classrooms without reliable connectivity.

This pilot study involved 13 participants, and the two tasks were given in a fixed sequence. A larger cohort with a counterbalanced task order and a classifier with more behavior classes are the next steps, together with EDA and PPG features computed on the device, so that the module reports physiology and behavior in real time.

## Conclusion

We demonstrated that the proposed wearable platform, which combines a custom sensing board, flexible electrodes and on-device processing, can capture physiological stress responses, task-related behavior and performance outcomes together during controlled cognitive testing. Both arithmetic tasks raised EDA-derived stress markers and pulse rate above rest. The hard condition increased perceived stress, reduced performance accuracy and increased scratch-work behavior, and it showed the larger mean rise in tonic EDA. These trends suggest that, even with a limited sample size, pairing multimodal wearable sensing with edge-AI behavior classification offers a viable framework for placing test-taking stress responses in context. Implemented at larger scale, such platforms could inform the design of assessment methods that sustain engagement by accounting for individual performance and cognitive load. As generative-AI tools continue to change how students learn and call traditional assessment techniques into question, AI-enabled monitoring of individual physiological and behavioral responses may support adaptive, learner-centered assessment.

## Experimental Section

### Wearable hardware

The module consists of an Arduino Nicla Sense ME board (nRF52832 microcontroller, 64 MHz Arm Cortex-M4, Bluetooth Low Energy; BHI260AP inertial measurement unit with accelerometer and gyroscope; 22.86 mm by 22.86 mm) and a custom two-layer printed circuit board (26.8 mm by 35.4 mm; 36 components) with the EDA front end and the PPG sensor (Fig. 2; Supplementary Figs. S1 and S2). The two boards are joined by pin headers, and the Nicla board supplies 3.3 V and reads both front ends over a shared I^2^C bus with 10 kΩ pull-up resistors on the custom board. The custom board provides two electrode pads on its skin side and a flat flexible cable connector for external electrodes. The palm electrodes are gold pads fabricated by electron-beam evaporation of gold, with a chromium adhesion layer, on polyimide through a shadow mask (CHA evaporator). PPG was acquired with a MAX30102 sensor (Analog Devices) on the skin side of the custom board, which integrates red (660 nm) and infrared (880 nm) light-emitting diodes with their drivers, a photodiode, ambient-light cancellation and an analog-to-digital converter, and which takes its 1.8 V supply from an MCP1703 regulator (Microchip). The sensor was read in reflectance mode with the infrared diode at a current of about 6.4 mA; the red diode ran at about 2 mA and was not used. The sensor sampled at 400 samples per second with averaging over four samples (100 records per second) and a pulse width of 411 µs. The components cost about US$31 for the custom board and US$80 to 85 for the complete module (prices for a single unit, without cable and electrodes).

In the study the module was worn on the dominant wrist and secured with adhesive, and the skin side of the board was insulated to prevent short circuits. EDA was recorded from the palm of the same hand with gel electrodes (Uni-Patch) in contact with the gold electrode pads. The module was powered over USB and streamed the EDA in microsiemens, the infrared PPG counts and the classifier output over a serial link at 115,200 baud, at about 50 lines per second with one EDA reading and one PPG sample per line. The firmware also supports Bluetooth Low Energy, and the module also runs from a 3.3 V lithium-ion battery; the serial link was chosen to keep the streams aligned with the task log.

### EDA front end and resistance calibration

The EDA front end follows the design of Poh et al. ^40^. It uses an AD5593R converter (Analog Devices) to generate the excitation and to read the analog voltages, and a TLV9102 dual operational amplifier (Texas Instruments). The skin is connected between the excitation node (*V*_CC_) and the inverting input of the first amplifier, whose feedback resistor *R*_f_ converts the skin current into the output voltage *V*_O_. The second amplifier sets the bias voltage *V*_B_ at the non-inverting input of the first by feedback from the output, as in Poh et al.; it is an inverting low-pass stage (100 kΩ input and feedback resistors, 100 nF) referred to half the excitation voltage, so that *V*_B_ moves with the skin conductance (Fig. 2c and Supplementary Fig. S1). The skin current *I*_skin_ = (*V*_CC_ − *V*_B_)*/R*_skin_ flows through the feedback resistor, so that *I*_skin_ = (*V*_B_ − *V*_O_)*/R*_f_, which gives equation (1) (Supplementary Section S1). In the study *R*_f_ was 1 MΩ and the excitation voltage 2.4 V, and the firmware calculated the conductance for every reading from the measured excitation, bias and output voltages. For calibration, twelve fixed resistors from 38 to 464 kΩ, measured with a multimeter, were connected in place of the skin; each was read three times, and the resistance calculated from the mean of the measured voltages was compared with the known resistance. The mean absolute error over the twelve resistors was 5.0 kΩ (2.1% on average; Supplementary Fig. S3 and Supplementary Section S1).

### Behavior classifier

The classifier was developed in Edge Impulse ^42^. Three-axis accelerometer data from the Nicla Sense ME were recorded at 20 Hz while the wearer rested the hand (idle), used a computer mouse or wrote on paper, and the recordings were labeled by activity. Seven people contributed data, none of whom took part in the study. The data set comprises 57 continuous recordings of 9 to 60 s (50 min 56 s in total; Supplementary Table S5). Whole recordings were assigned to the training set (47 recordings, 81%) or to the test set (10 recordings, 19%) before the signal was cut into windows, so that no window of a test recording appears in the training set. The signal was cut into 2 s windows that advance in steps of 200 ms, and each window was converted to spectral features with a 64-point fast Fourier transform and normalized with a standard scaler. The 111 features were passed to a neural network with two fully connected hidden layers and three outputs, which was trained for 20 cycles at a learning rate of 0.0005; 20% of the training windows were held out as the validation set during training. Seven sizes of the hidden layers were compared, from 8 and 4 units to 216 and 216 units, for accuracy and for the flash memory reported by Edge Impulse for the Nicla Sense ME (515.1 kB available). The selected network (64 and 32 units) was quantized to 8-bit integers (INT8) and deployed on the Nicla Sense ME, where it makes one inference for each 2 s window, without overlap, and streams the three class probabilities on one line. Edge Impulse estimates about 2 ms for the feature extraction and 3 to 4 ms in total per window on this device.

All accuracies are those of the INT8 networks, with every window assigned to its most probable class (validation, 2,386 windows; test, 2,820 windows for every network size). Confusion matrices have the true classes as rows, and precision, recall and F1 score per class and the macro-averaged F1 score were calculated from their counts. A second model with six classes (idle, keyboard, mouse, phone, trackpad and writing; 108 input features, hidden layers of 64 and 32 units, no dropout) was trained on data from the same seven people (251.7 min for training and 39.9 min for testing) for 30 cycles at a learning rate of 0.001 with a batch size of 32 (Supplementary Figs. S5 and S6 and Supplementary Tables S4 and S5).

### Participants and protocol

Thirteen healthy adults took part, each in one session (5 women and 8 men; age 18 to 39 years, mean 26.0 years, s.d. 5.8 years). They were recruited through an online forum for university students and by word of mouth, and one reported being left-handed. Volunteers with a health condition such as epilepsy, or with a mental-health condition, that would make a stress test unsuitable were not eligible. The study was approved by the Institutional Review Board of the University of Southern California (HS-25-00142), and all participants gave written informed consent before the procedures. Each participant received a gift card worth US$50.

Each participant completed two computerized multiple-choice arithmetic tasks sequentially (low difficulty, then high difficulty), and the two tasks were recorded separately. A recording began with a rest period of 3 min, followed by the task instructions, the task and a recovery period of 3 min; during rest and recovery, participants closed their eyes and listened to relaxing music. Pen and scratch paper were available in both tasks, and participants were free to use them. In the low-difficulty task, participants had 3 min (median logged duration 186 s) to answer as many mental-arithmetic questions as possible by selecting one of four options with the mouse. The software generated questions at two levels: basic arithmetic, number comparisons and simple number patterns, with a limit of 10 s per question, and two-step arithmetic and percentages, with a limit of 15 s. Every participant started at the first level, moved to the second after two consecutive correct answers and returned to the first after two consecutive wrong or missed answers, so the number of questions differed between participants. In the high-difficulty task, participants answered ten questions drawn at random without replacement from a bank of 15 multistep problems on algebra, rates, percentages, mixtures and geometry. They selected one of four options with the mouse, and each question had a limit of 50 s, after which it was logged as missed. The software showed visual feedback after every answer or timeout and, in the high-difficulty task, also played tones. It was written in Python with a Tkinter interface and logged the start and end of the rest, task and recovery periods, the timing of each question, the selected and the correct answer and the outcome. After each recovery period, participants rated their stress, the perceived difficulty and their mental effort on scales of 1 to 10. Performance accuracy is the fraction of logged questions answered correctly, with missed questions in the denominator.

The analysis includes 13 participants with both recordings (26 recordings and 606 logged questions). Complete pairs of values were available for 13 participants for performance accuracy, tonic and phasic EDA, SCR rate, pulse rate and SDNN, for 12 participants for the three ratings and for the behavior probabilities, and for 11 participants for pulse morphology and for SCR amplitude. A Shimmer3 GSR+ unit was recorded at the same time in some sessions. For two participants the cohort measures were computed from the Shimmer recordings, and for the participant of the device comparison the Shimmer EDA was used together with the PPG of the module; pulse morphology was analyzed only in PPG from the module. For one participant the idle probability was calculated as one minus the probabilities of the other two classes.

### Synchronization and quality control

The firmware streamed paired EDA and infrared PPG samples at a median rate of 50.06 samples per second per recording (range 50.04 to 50.08; 22 recordings of the 11 participants with PPG from the module). The timestamps were assigned by the computer on arrival of each line and were unevenly spaced (median interval 9.8 ms; interquartile range 3.6 to 26.2 ms), so the signals were resampled to a 50 Hz grid by linear interpolation before filtering. Task events were aligned with each recording by expressing them relative to its first physiological sample, and samples were assigned to phases by the logged boundaries. Filters were applied within continuous segments; a segment ended at a gap of more than 1.5 grid intervals or at invalid input. Gaps and sensor interruptions were kept in quality masks. Two dropouts in the high-difficulty recording of Fig. 5 (208.60 to 208.94 s and 213.28 to 217.80 s) were bridged by linear interpolation before EDA processing so that the trace could be displayed; these samples were flagged, excluded from all summaries, and SCRs spanning them were not counted.

### Comparison with the reference device

The reference was a Shimmer3 GSR+ unit with optical pulse sensor (Shimmer), worn on the non-dominant hand, which recorded EDA from the palm with standard gel electrodes and PPG from the index finger at 200 Hz. The comparison uses the two recordings of one participant, in whom the module was worn on the same hand as the Shimmer unit. Six logged phase events common to the two recordings defined the clock offset between the devices. EDA from each device was processed as described below and standardized (*z*-score) per device and component over the samples that were valid in both, on the shared 50 Hz grid; agreement is given as the Pearson correlation and the root-mean-square error in standardized units. For the waveform excerpt, the Shimmer PPG and its peak markers were shifted by an additional 0.30 s (first recording) or 0.32 s (second recording), estimated by cross-correlation over *±*0.5 s, and the excerpt from 130 to 140 s was standardized per device. Pulse rate and SDNN were compared in 30 s windows stepped by 5 s on the event-aligned clock. Bland–Altman statistics ^41^ were calculated on the same windows as the mean of the differences (wearable minus Shimmer) and the limits of agreement (mean *±* 1.96 standard deviations).

### EDA processing

EDA was cleaned with the fourth-order 3 Hz low-pass filter of NeuroKit2^44^. The cleaned signal was split into a tonic component (low-pass at 0.05 Hz) and a phasic component (high-pass at 0.05 Hz), and the phasic component was smoothed with a second-order 0.5 Hz Butterworth low-pass filter applied forward and backward. Tonic EDA was summarized by its mean in microsiemens and phasic EDA by the root mean square of the smoothed phasic signal over valid samples.

SCR candidates were local maxima of the smoothed phasic signal. Amplitude was measured from the nearest preceding trough to the peak. A candidate was accepted if its rise lasted 0.5 to 5.0 s and its amplitude cleared two thresholds: a recording-level floor, the greater of 0.01 µS and three times the tenth percentile of the noise scale of detrended 10 s segments (1.4826 times the median absolute deviation), and a local threshold, twice the greater of 0.01 µS and the scaled median absolute deviation of the difference between raw and cleaned EDA in the surrounding 10 s. In addition, the peak prominence had to reach 7.5% of the largest prominence in the segment, or the signal had to fall by at least 0.35 µS at 0.05 µS/s or faster to the next trough. SCR rate is the number of accepted peaks per minute of usable EDA; a period without accepted peaks has a rate of zero and no amplitude. Supplementary Section S5 compares this detector with the default peak detection of NeuroKit2 on the same phasic signal (Supplementary Fig. S9).

### PPG processing

The PPG signal was filtered with second-order Butterworth filters, from 0.5 to 4 Hz for peak detection and from 0.5 to 8 Hz for display, and a low-pass filter at 8 Hz gave the non-pulsatile (DC) level. Candidate systolic peaks were detected with the method of Elgendi et al. as implemented in NeuroKit2^44,45^, and each peak and its bounding troughs were then screened: the rise had to be positive, the fall negative, and the ratio of the fall slope to the rise slope had to lie between zero and one. When a candidate failed this screening, the procedure considered the neighboring troughs and an alternative local maximum of the same pulse wave, a step that we call peak refinement. It replaced 91 of the 20,184 peaks in the 22 recordings with PPG from the module. Of two accepted peaks 300 ms apart or closer, the one with the smaller ratio was kept. A pulse interval was valid if both of its peaks were accepted, lay in the same continuous segment and were 375 to 1500 ms apart. Missing beats were not inserted. Supplementary Section S5 evaluates the peak refinement on public recordings with a simultaneous electrocardiogram (Supplementary Figs. S10 to S13).

Pulse rate is 60,000 divided by the mean valid interval in milliseconds, and SDNN is the sample standard deviation of the valid intervals, a measure of pulse-rate variability ^11^. Both were evaluated in 30 s windows stepped by 5 s that held at least 90% valid data, no invalid run longer than 0.5 s and at least two valid intervals for pulse rate or five for SDNN, and were averaged over the windows of a phase. Pulse fall time is the interval from a peak to the following trough. AC/DC is 100 times the trough-to-peak amplitude of the detection waveform divided by the mean raw infrared signal over the pulse, in percent.

### Behavior summaries and phase alignment

The class probabilities were used as reported by the device. The scratch-work probability is the class probability of writing, and the mouse-use probability that of mouse use. For the comparison between tasks, the scratch-work probability of a participant is the mean over non-overlapping 10 s bins that lay entirely within the task and held at least 9 s of valid data. For the composition of behavior (Fig. 7a), the three class probabilities were averaged over all valid samples of a phase and then over participants; the two summaries of the scratch-work probability therefore differ slightly (0.375 and 0.379 for the high-difficulty task). For the cohort time courses (Supplementary Figs. S8, S14 and S15), each phase and each gap between phases was mapped to its median duration in that task, and means and standard errors were calculated over participants at time points covered by at least 80% of the cohort.

### Resting reference

The resting reference is the interval from 120 to 180 s after the start of the rest period. It was chosen among four candidate windows by the absolute slopes of tonic EDA and pulse rate within the window, with equal weight for the two measures and for the recordings, before any task contrast was calculated (Supplementary Table S6). For each participant and measure, the shared reference is the mean of the reference values of the two recordings, and changes are task minus reference. The analysis was repeated with the reference of each recording (Supplementary Tables S10 and S11). For the SCR measures, the full rest period was used when the reference window held fewer than three eligible events. Ratings, performance accuracy, the scratch-work probability, SCR rate and SCR amplitude are compared between tasks as task values; tonic EDA, phasic EDA, pulse rate, SDNN, AC/DC and fall time are compared as changes from the reference.

### Analysis around the answers

Time zero is the submission of an answer or the logged timeout, and the onset of a question was reconstructed from its logged duration and end. For each question, the last 10 s before time zero that lay within the question served as reference. Tonic EDA, phasic EDA RMS, SCR rate and pulse rate were calculated in consecutive 5 s bins from −10 to 20 s and expressed relative to that reference. Bins had to hold valid signal and lie within the task, and bins before time zero within the current question. Wrong and missed questions were pooled. Values were averaged within participant and outcome, for participants with at least two usable questions per outcome and bin, and then across participants with equal weight.

### Statistical analysis

#### Pre-processing

Signals were filtered and screened as described above. No outliers were removed; samples, pulse intervals and windows that failed the stated validity criteria were excluded, and missing values were excluded endpoint by endpoint. EDA was standardized (*z*-score) only for the comparison between devices.

#### Data presentation

Cohort values are means over participants; Fig. 6 shows means with percentile 95% confidence intervals from 20,000 bootstrap resamples of intact participant pairs, and time courses show means *±* standard error of the mean.

#### Sample size

The unit of analysis is the participant (*n* = 13; *n* = 12 for behavior and for ratings, *n* = 11 for pulse morphology and SCR amplitude between tasks, *n* = 7 for SCR amplitude against rest), with complete pairs for each endpoint; no sample-size calculation was performed for this pilot study. Windows and questions were never treated as independent participants.

#### Statistical methods

Paired comparisons used two-sided exact Wilcoxon signed-rank tests ^46^, with zero differences omitted and average ranks for ties. *P* values were adjusted by the Benjamini–Hochberg procedure ^47^ separately over the 12 comparisons between tasks and over the 16 comparisons of task against rest (eight physiological measures in two tasks), and an adjusted *P* below 0.05 was taken as significant; the adjusted values are listed as *q* in the Supporting Information. The stress rating was compared between the tasks in one separate test. Effect sizes are paired rank-biserial correlations ^48^. Agreement between devices is described by Pearson correlation, root-mean-square error and Bland–Altman bias and limits of agreement. The curves around the answers are described by their means and standard errors. Associations across participants (number of answers in the low-difficulty task, ratings and performance accuracy against physiological and behavioral measures) used Pearson correlations with two-sided *P* values and are exploratory; adjusted values are given with the tables of the Supporting Information.

#### Software

Analyses were run in Python with NumPy, pandas, SciPy and NeuroKit2, and figures were drawn with Matplotlib.

## Supporting Information

Supporting Information is available with this manuscript. **Supplementary Video 1**. Narrated overview of the platform and the pilot study (file Supp_Video_1.mp4; MP4 with H.264 video and AAC audio, 73 s). It shows the two boards with measured EDA and PPG excerpts, the classification of wrist motion on the device, the recording of one participant in the high-difficulty task and the comparison of the two tasks.

## Acknowledgements

This work was supported by the National Institutes of Health (R61MH135407). M.F. acknowledges support from the Schlumberger Foundation Faculty for the Future fellowship. The funders played no role in study design, data collection, analysis and interpretation of data, or the writing of this manuscript.

## Conflict of Interest

The authors declare no conflict of interest.

### Author Contributions

M.F. contributed to all parts of the work: hardware, firmware, classifier, experiments, data analysis and writing. H.R. tested the circuits, designed the printed circuit board, and contributed to the firmware. A.C. implemented the classifier and experiments. T.Z. and A.N. developed the experiment software. P.R. contributed to the signal processing. S.T. contributed to the experiments. R.K. contributed to the experiments and the signal processing. Y.K. supervised the project and acquired the funding. All authors reviewed the manuscript.

### Data Availability Statement

The data that support the findings of this study are available from the corresponding author upon reasonable request. Source data for the figures and tables are provided with the submission.

### Use of Artificial Intelligence Tools

During the preparation of this work, the authors used Claude (Anthropic) to improve the clarity, flow and grammar of the text and Jenni AI to search the literature. In the benchmark of Supplementary Section S5, pulse landmarks were marked by Codex (OpenAI) without access to the detector outputs and were checked by an author. The authors reviewed and edited the content and take full responsibility for the content of the publication.

