## Supplementary Information for "Edge-AI-driven analysis of cognitive test-taking behavior with a wearable stress monitoring platform"

[a] Ming Hsieh Department of Electrical and Computer Engineering, University of Southern California, Los Angeles, CA 90007, USA
[b] The Institute for Technology and Medical Systems (ITEMS), Keck School of Medicine, University of Southern California, Los Angeles, CA 90007, USA
[c] Alfred E. Mann Department of Biomedical Engineering, University of Southern California, Los Angeles, CA 90007, USA
[d] Department of Electrical and Electronic Engineering, Bangladesh University of Engineering and Technology, Dhaka 1205, Bangladesh
[e] Department of Electrical and Computer Engineering, Carnegie Mellon University, Pittsburgh, PA 15213, USA
[f] Engineering Medicine Program, Texas A&M University, Houston, TX 77030, USA
[*] Corresponding author. Email: yasser.khan@usc.edu


#### This file includes

Supplementary Sections S1 to S10
Supplementary Figures S1 to S17
Supplementary Tables S1 to S16
Legend of Supplementary Video 1
Supplementary References

#### Other Supporting Information for this manuscript

Supplementary Video 1 (file `Supp_Video_1.mp4`)

### Contents



| | | |
|---|---|---|
| **S1** | **Hardware and EDA front end** | **2** |
| **S2** | **Comparison with the reference device** | **4** |
| **S3** | **Behavior classifier** | **5** |
| **S4** | **Tasks, resting reference and behavior** | **6** |
| **S5** | **Detection of skin conductance responses and pulse peaks** | **9** |
| **S6** | **Cohort time courses of the PPG measures** | **14** |
| **S7** | **Statistical tables** | **16** |
| **S8** | **Exploratory associations** | **18** |
| **S9** | **Tables of the peak-refinement benchmark** | **20** |
| **S10** | **Source data and code** | **20** |
| **Supplementary Video 1** | | **20** |

### S1 Hardware and EDA front end

Figure S1 gives the circuit schematic of the integrated EDA–PPG board and Fig. S2 its layout. The block schematic is in main-text Fig. 2c. The board measures 26.8 mm by 35.4 mm, has two copper layers and carries 36 components.

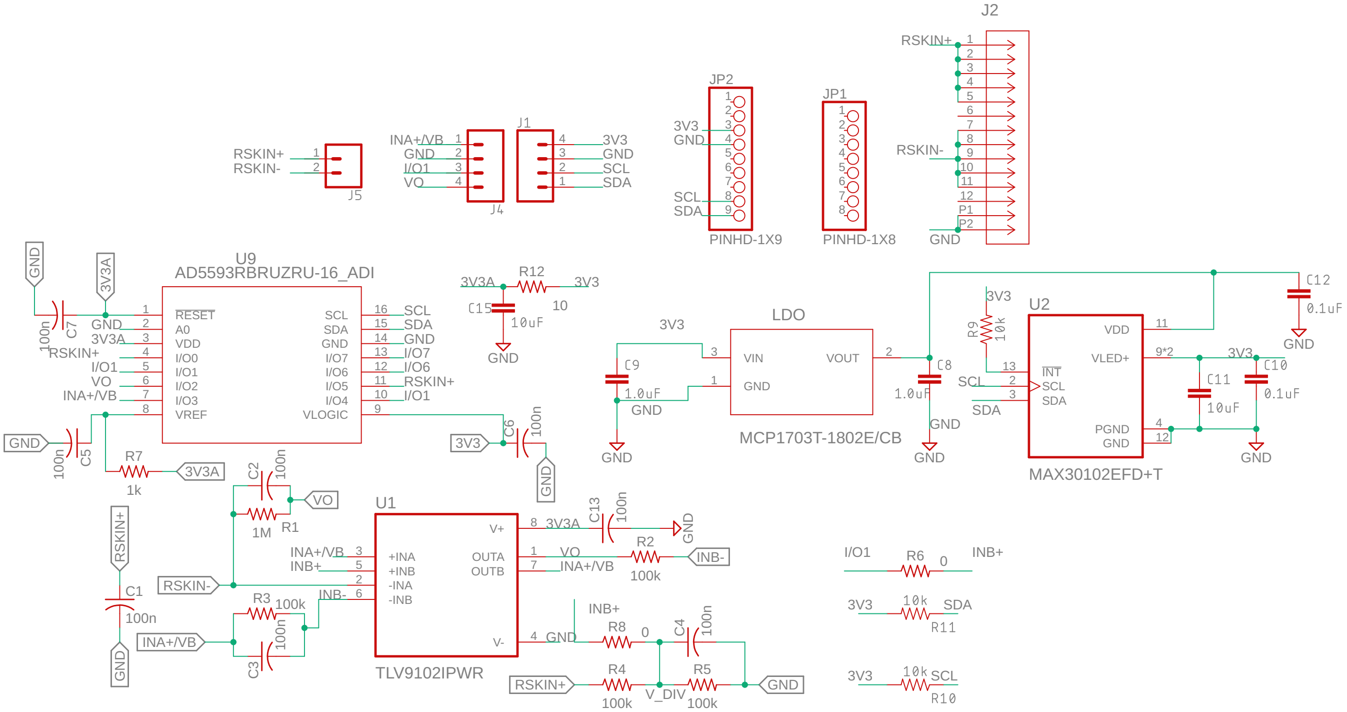


**Figure S1. Circuit schematic of the integrated EDA–PPG board.** The board holds the AD5593R converter (U9), the TLV9102 dual operational amplifier (U1) with the feedback network (R1, 1 MΩ, in parallel with C2) and the bias stage of the EDA front end (R2 and R3, 100 kΩ; C3, 100 nF; reference divider R4 and R5), the MCP1703 1.8 V regulator, the MAX30102 optical sensor (U2), the 10 kΩ pull-up resistors of the $I^2C$ bus (R10 and R11), the pin headers to the Nicla Sense ME (JP1 and JP2) and the electrode connectors (J2 and J5).

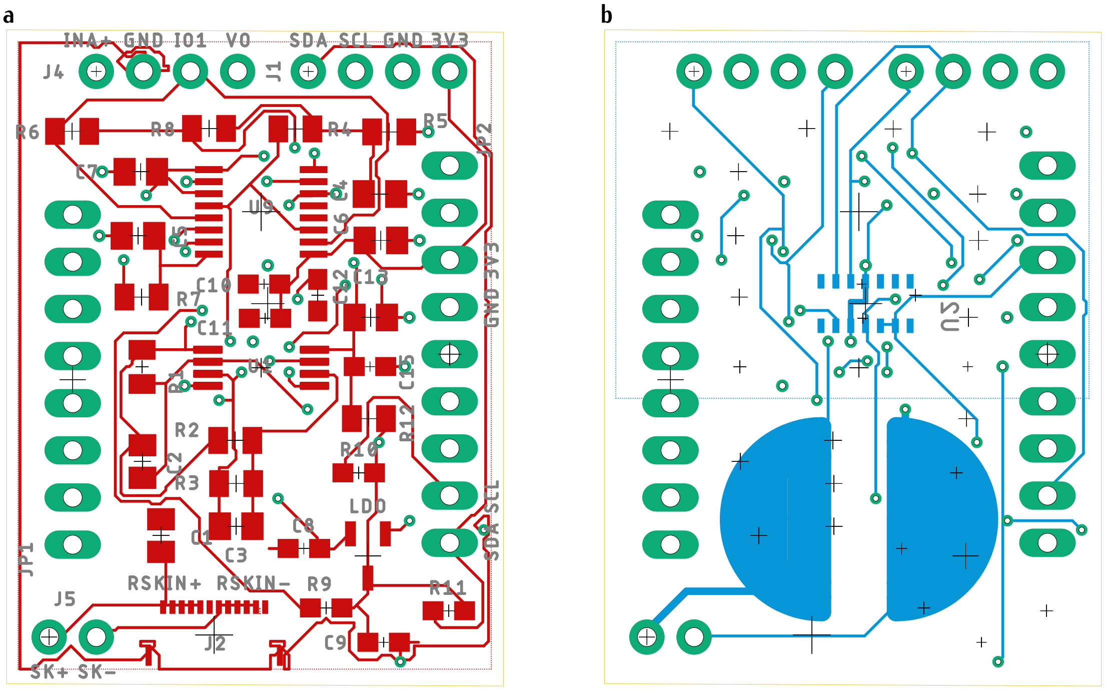


**Figure S2. Layout of the integrated EDA–PPG board.** **a**, Top copper layer (red) with the component outlines and the header and connector pads. **b**, Bottom copper layer (blue) with the two electrode pads on the skin side.

#### S1.1 Skin conductance from the measured voltages

The EDA front end (main-text Fig. 2c) follows the design of Poh et al. [S1]. The skin, represented by the resistance $R_{\text{calc}}$, is connected between the excitation node at $V_{\text{CC}}$ and the inverting input of the first operational amplifier. The second amplifier sets the bias voltage $V_{\text{B}}$ at the non-inverting input of the first by feedback from the output: it is an inverting low-pass stage (R2 and R3 with C3) referred to half the excitation voltage (divider R4 and R5), so that $V_{\text{B}}$ moves with the skin conductance and the output stays within range. The converter measures $V_{\text{CC}}$, $V_{\text{B}}$ and $V_{\text{O}}$ for every reading. Under ideal behavior of the first amplifier, its inverting input is at $V_{\text{B}}$, so the current through the skin is

$$I_{\text{skin}} = \frac{V_{\text{CC}} - V_{\text{B}}}{R_{\text{calc}}}. \tag{S1}$$

The same current flows through the feedback resistor $R_{\text{f}}$ and produces the output voltage $V_{\text{O}}$:

$$I_{\text{skin}} = \frac{V_{\text{B}} - V_{\text{O}}}{R_{\text{f}}}. \tag{S2}$$

Equating equations (S1) and (S2) gives the calculated skin resistance and the corresponding output voltage,

$$R_{\text{calc}} = R_{\text{f}} \, \frac{V_{\text{CC}} - V_{\text{B}}}{V_{\text{B}} - V_{\text{O}}}, \qquad V_{\text{O}} = V_{\text{B}} - \frac{R_{\text{f}}}{R_{\text{calc}}} \, (V_{\text{CC}} - V_{\text{B}}). \tag{S3}$$

EDA is commonly expressed as a conductance, the reciprocal of this resistance:

$$G_{\text{skin}} = \frac{1}{R_{\text{calc}}} = \frac{V_{\text{B}} - V_{\text{O}}}{R_{\text{f}} \, (V_{\text{CC}} - V_{\text{B}})}, \qquad G_{\text{skin}} \, (\text{µS}) = 10^6 \, \frac{V_{\text{B}} - V_{\text{O}}}{R_{\text{f}} \, (V_{\text{CC}} - V_{\text{B}})} \tag{S4}$$

with $R_{\text{f}}$ in ohms. Equation (S4) holds for the measured voltages whatever the value of the bias voltage. For calibration, fixed resistors $R_{\text{known}}$ were used in place of the skin, and the calculated resistance was compared with the known one by the mean absolute error over the $N$ tested resistors (Fig. S3):

$$\text{MAE} = \frac{1}{N} \sum_{i=1}^{N} \left| R_{\text{calc},i} - R_{\text{known},i} \right|. \tag{S5}$$

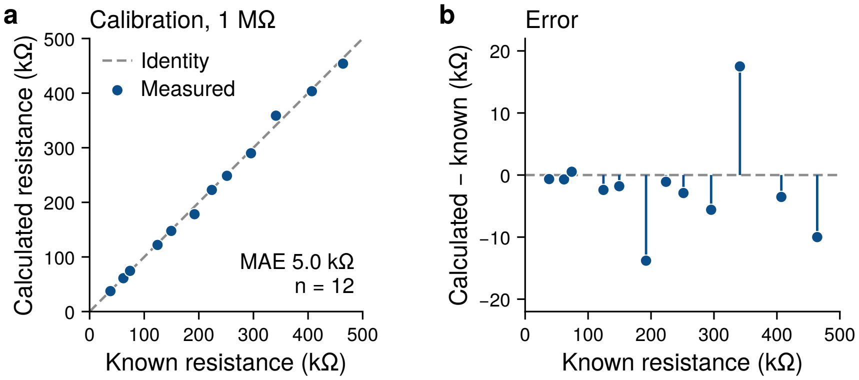


**Figure S3. Resistance calibration of the EDA front end with the 1 MΩ feedback resistor.** **a**, Resistance calculated from equation (S3) against the known resistance connected in place of the skin, for twelve resistors from 38 to 464 kΩ. The dashed line is the line of identity. **b**, Difference between the calculated and the known resistance. Each point is the mean of three readings. MAE, mean absolute error.

The study recordings used a feedback resistor of 1 MΩ and an excitation voltage of 2.4 V. Twelve fixed resistors, whose resistance was measured with a multimeter, were each read three times; the means of the readings were:

| | | | | | | | | | | | | |
|---|---|---|---|---|---|---|---|---|---|---|---|---|
| Known resistance (kΩ) | 38.1 | 61.8 | 74 | 124.4 | 149.5 | 192.1 | 223.8 | 251.5 | 295.5 | 341.2 | 407 | 464 |
| Calculated resistance (kΩ) | 37.5 | 61.1 | 74.5 | 122.0 | 147.7 | 178.3 | 222.7 | 248.6 | 289.9 | 358.7 | 403.5 | 454.0 |
| Error (kΩ) | −0.6 | −0.7 | +0.5 | −2.4 | −1.8 | −13.8 | −1.1 | −2.9 | −5.6 | +17.5 | −3.5 | −10.0 |
| Error (%) | −1.7 | −1.1 | +0.7 | −1.9 | −1.2 | −7.2 | −0.5 | −1.2 | −1.9 | +5.1 | −0.9 | −2.2 |
| Known conductance (µS) | 26.25 | 16.18 | 13.51 | 8.04 | 6.69 | 5.21 | 4.47 | 3.98 | 3.38 | 2.93 | 2.46 | 2.16 |
| Calculated conductance (µS) | 26.70 | 16.37 | 13.42 | 8.20 | 6.77 | 5.61 | 4.49 | 4.02 | 3.45 | 2.79 | 2.48 | 2.20 |

The mean absolute error over the twelve resistors is 5.0 kΩ, or 2.1% of the known resistance on average, and a straight line through the readings has a slope of 0.997 ($R^2 = 0.997$). The resistors cover conductances from 2.2 to 26 µS; in this range the calculated conductance was within 0.2 µS of the known value for ten of the twelve resistors and within 0.5 µS for all.

### S2 Comparison with the reference device

Main-text Fig. 3 shows the first of the two paired recordings of the participant in whom the module was compared with the Shimmer3 GSR+ unit. The Shimmer unit was worn on the non-dominant hand and recorded EDA from the palm and PPG from the index finger at 200 Hz; for this comparison the module was worn on the wrist of the same hand, with its EDA electrodes on the same palm. Figure S4 shows the second, and Table S1 gives the Bland–Altman statistics of both.

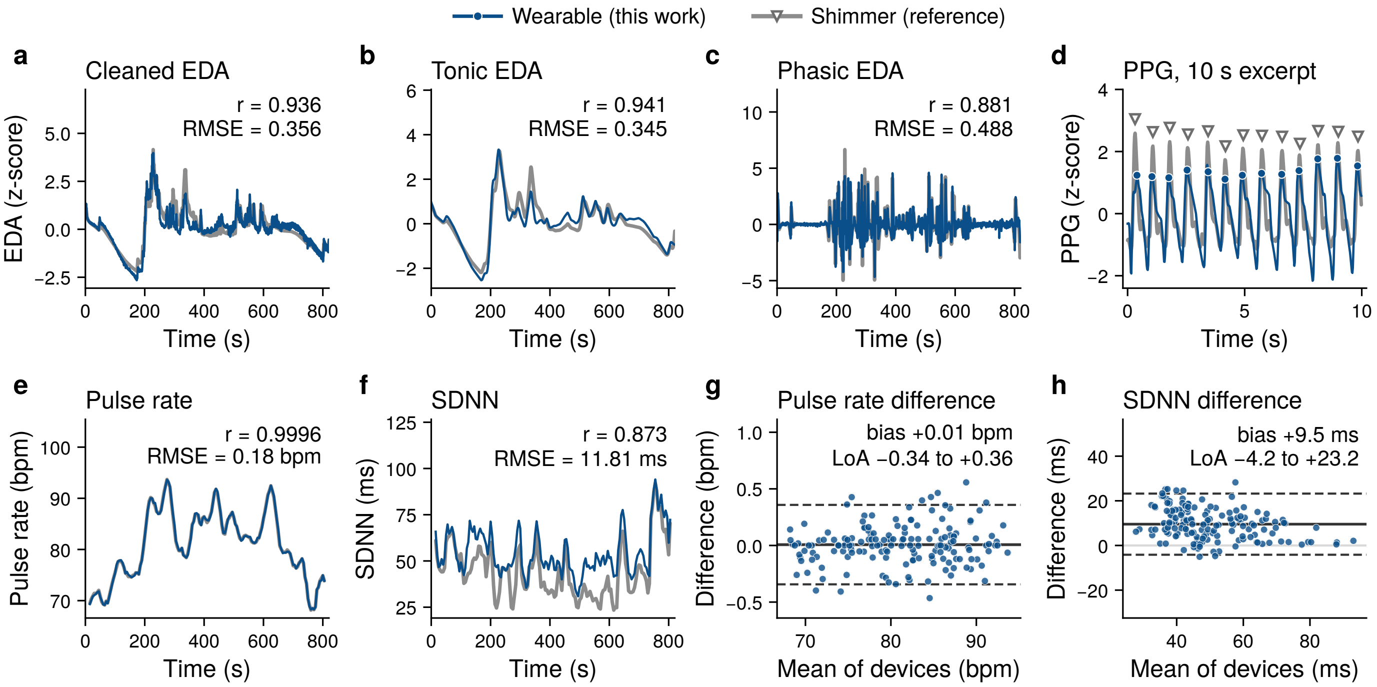


**Figure S4. Agreement with the Shimmer reference device in the second recording.** High-difficulty recording of the participant of main-text Fig. 3; panels as in that figure. **a–c**, Cleaned (**a**), tonic (**b**) and phasic (**c**) EDA, standardized per device over 41,030 paired samples at 50 Hz. **d**, PPG excerpt of 10 s with the detected pulse peaks, after a display shift of 0.32 s. **e**, **f**, Pulse rate (**e**) and SDNN (**f**) in 30 s windows stepped by 5 s ($n = 159$ windows). **g**, **h**, Bland–Altman plots for pulse rate (**g**) and SDNN (**h**); differences are wearable minus Shimmer, the solid line is the bias and the dashed lines are the 95% limits of agreement (LoA). $r$, Pearson correlation; RMSE, root-mean-square error.

**Table S1. Bland–Altman statistics for pulse rate and SDNN.** Differences are wearable minus Shimmer in 30 s windows stepped by 5 s; the limits of agreement are the bias ± 1.96 standard deviations of the differences. The windows overlap and are not independent, so the limits describe the spread within each recording.

| Recording | Measure | Windows | Bias | s.d. of differences | 95% limits of agreement | RMSE | $r$ |
|---|---|---:|---:|---:|---|---:|---:|
| 1 | Pulse rate (bpm) | 108 | −0.04 | 0.30 | −0.63 to 0.56 | 0.30 | 0.9994 |
| 1 | SDNN (ms) | 108 | 7.56 | 11.16 | −14.32 to 29.44 | 13.44 | 0.8547 |
| 2 | Pulse rate (bpm) | 159 | 0.01 | 0.18 | −0.34 to 0.36 | 0.18 | 0.9996 |
| 2 | SDNN (ms) | 159 | 9.54 | 6.99 | −4.16 to 23.23 | 11.81 | 0.8732 |

### S3 Behavior classifier

Table S2 lists the per-class metrics of the deployed three-class network (main-text Fig. 4c–e), and Table S3 the comparison of network sizes (main-text Fig. 4b). Figures S5 and S6 and Table S4 document the extension to six classes, which adds keyboard, phone and trackpad use. Table S5 gives the amount of labeled data per class.

*Scoring.* All accuracies are those of the 8-bit (INT8) networks, with each of the 2,820 test windows (1,162 idle, 582 mouse use and 1,076 writing) assigned to its most probable class. The network with 64 and 32 hidden units is the most accurate of the six that fit the flash memory (Table S3).

*Training data.* Seven people contributed the labeled acceleration data, and none of them took part in the study. The data set comprises 57 continuous recordings of 9 to 60 s, 50 min 56 s in total. Whole recordings were assigned to the training set (47 recordings, 81%) or to the test set (10 recordings, 19%) before the signal was cut into windows, so no window of a test recording appears in the training set. Windows of 2 s advance in steps of 200 ms. During training, 20% of the training windows were held out as the validation set.

**Table S2. Per-class metrics of the three-class INT8 network.** Calculated from the confusion counts of main-text Fig. 4c,d. For the rows that cover all classes, the recall column gives the overall accuracy and the F1 column the macro-averaged F1 score.

| Split | Class | Windows | Precision (%) | Recall (%) | F1 (%) |
| --- | --- | ---: | ---: | ---: | ---: |
| Validation | Idle | 1,140 | 98.2 | 98.2 | 98.2 |
| Validation | Mouse | 507 | 96.5 | 96.6 | 96.6 |
| Validation | Writing | 739 | 99.5 | 99.3 | 99.4 |
| Validation | All classes (accuracy, macro F1) | 2,386 | | 98.2 | 98.1 |
| Test | Idle | 1,162 | 88.9 | 92.9 | 90.9 |
| Test | Mouse | 582 | 87.5 | 85.4 | 86.4 |
| Test | Writing | 1,076 | 98.6 | 95.0 | 96.7 |
| Test | All classes (accuracy, macro F1) | 2,820 | | 92.2 | 91.3 |

**Table S3. Network sizes compared for the three-class classifier.** Test accuracy of the INT8 network on the same 2,820 windows for seven sizes of the two hidden layers. Flash is the memory reported by Edge Impulse for the Nicla Sense ME. Values from the Edge Impulse project.

| Hidden-layer units | Test accuracy (%) | Flash (kB) | Fits in 515.1 kB |
| --- | ---: | ---: | --- |
| 8 × 4 | 90.67 | 385.3 | yes |
| 16 × 8 | 90.64 | 386.3 | yes |
| 20 × 10 | 89.82 | 387.0 | yes |
| 32 × 16 | 91.52 | 388.6 | yes |
| 64 × 32 (deployed) | 92.16 | 393.6 | yes |
| 128 × 64 | 91.77 | 407.2 | yes |
| 216 × 216 | 92.41 | 518.6 | no |

**Table S4. Metrics of the six-class classifier** (idle, keyboard, mouse, phone, trackpad and writing; 108 input features, hidden layers of 64 and 32 units, no dropout; 30 training cycles, learning rate 0.001, batch size 32, validation set 20%). The rows give the INT8 network on the validation subset of the training data and on the test set. Precision, recall and F1 score are weighted by class size. ROC AUC, area under the receiver operating characteristic curve; values as reported by Edge Impulse.

| Set | Windows | Accuracy (%) | Weighted precision (%) | Weighted recall (%) | Weighted F1 (%) | ROC AUC | Loss |
| --- | ---: | ---: | ---: | ---: | ---: | ---: | ---: |
| Validation | 14,646 | 91.96 | 92.08 | 91.96 | 91.99 | 0.992 | 0.308 |
| Test | 7,856 | 82.31 | 84.41 | 82.31 | 82.49 | 0.974 | 0.878 |

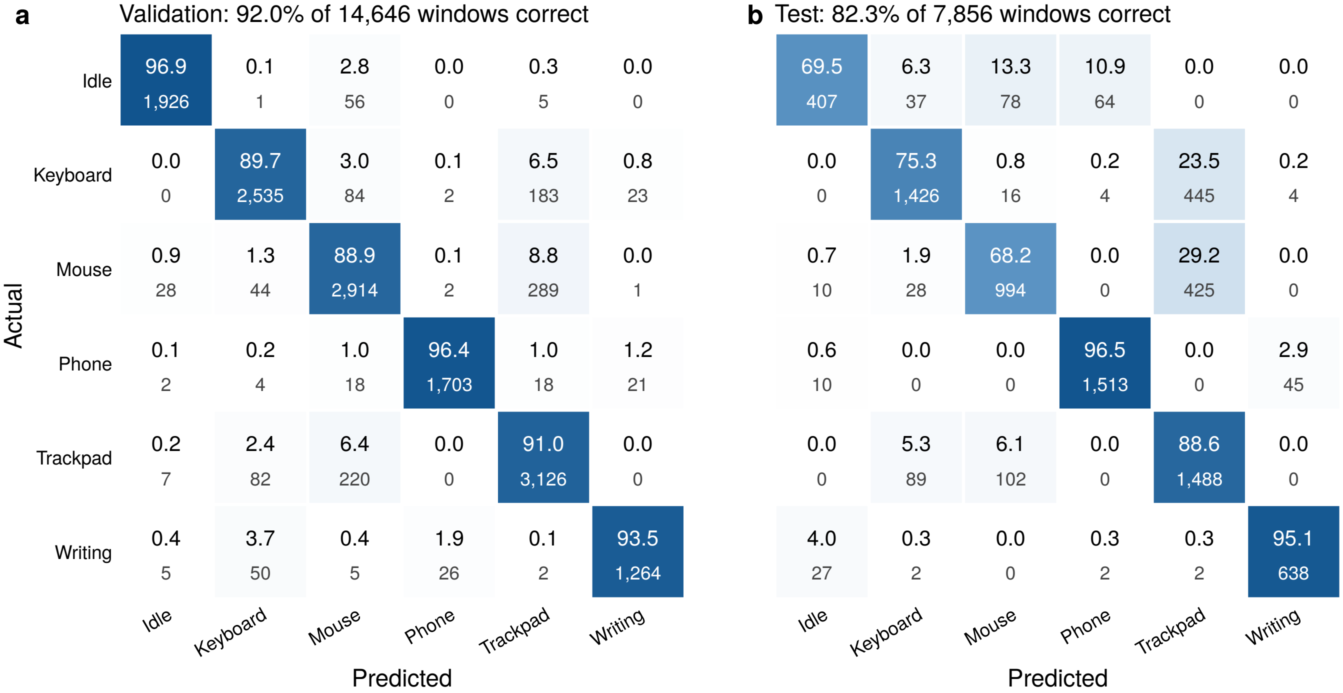


**Figure S5. Confusion matrices of the six-class INT8 classifier.** **a**, Validation windows, held out from the training data ($n = 14{,}646$; 92.0% correct). **b**, Test windows ($n = 7{,}856$; 82.3% correct). Rows are the true classes; each cell gives the percentage of its row and, below, the number of windows.

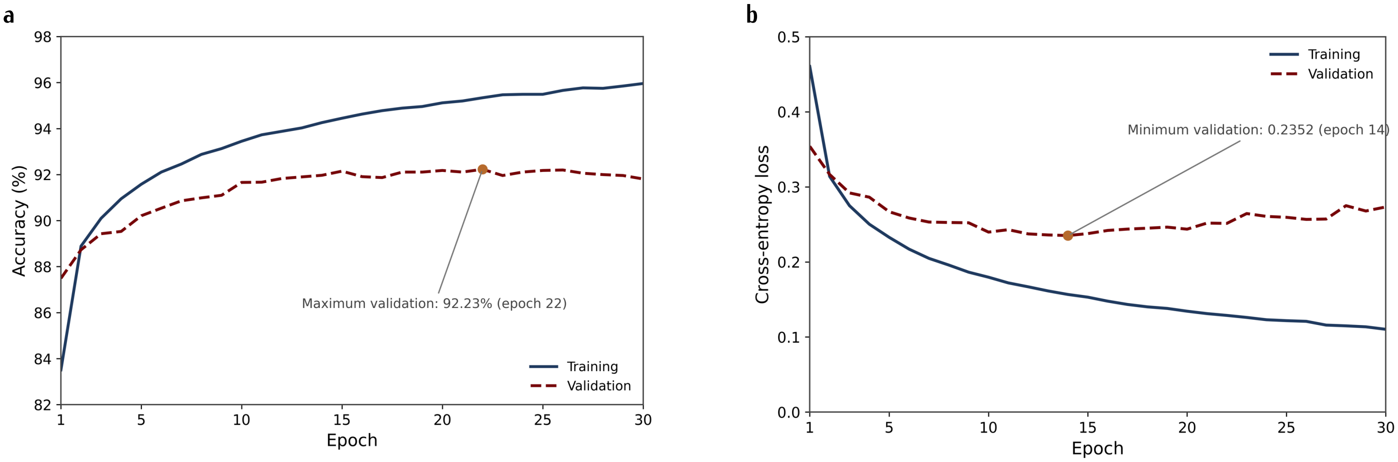


**Figure S6. Learning curves of the six-class model.** **a**, Training and validation accuracy over 30 training cycles; validation accuracy was highest at 92.23% in cycle 22. **b**, Training and validation cross-entropy loss; validation loss was lowest at 0.2352 in cycle 14. The curves belong to the training run whose INT8 validation accuracy of 91.96% is given in Table S4.

### S4 Tasks, resting reference and behavior

Both tasks were multiple-choice arithmetic tests with four options, run by the same software, and they were given sequentially. Pen and paper were available in both tasks. In the low-difficulty task the software generated questions at two levels. The first level comprised basic arithmetic, number comparisons and simple number patterns, with a limit of 10 s per question; the second comprised two-step arithmetic and percentages, with a limit of 15 s. Every participant started at the first level, moved to the second after two consecutive correct answers and returned to the first after two consecutive wrong or missed answers. In the high-difficulty task, ten questions were drawn without replacement from a bank of 15 multistep problems on algebra, rates, percentages, mixtures and geometry, each with a limit of 50 s. Figure S7 shows the resulting structure of the two tasks, Table S6 the choice of the resting reference, and Fig. S8 and Table S7 the behavior of the cohort over time.

**Table S5. Labeled acceleration data per class.** Duration of the training and test data of the two classifiers, recorded in seven people who did not take part in the study.

| | Three-class model (deployed) | | Six-class model | |
|---|---|---|---|---|
| Class | Training (min) | Test (min) | Training (min) | Test (min) |
| Idle | 19.1 | 4.0 | 34.3 | 6.5 |
| Keyboard | | | 48.5 | 7.2 |
| Mouse | 8.8 | 2.0 | 56.0 | 7.5 |
| Phone | | | 29.4 | 6.0 |
| Trackpad | | | 59.7 | 6.4 |
| Writing | 13.3 | 3.7 | 23.8 | 6.3 |
| Total | 41.2 | 9.7 | 251.7 | 39.9 |

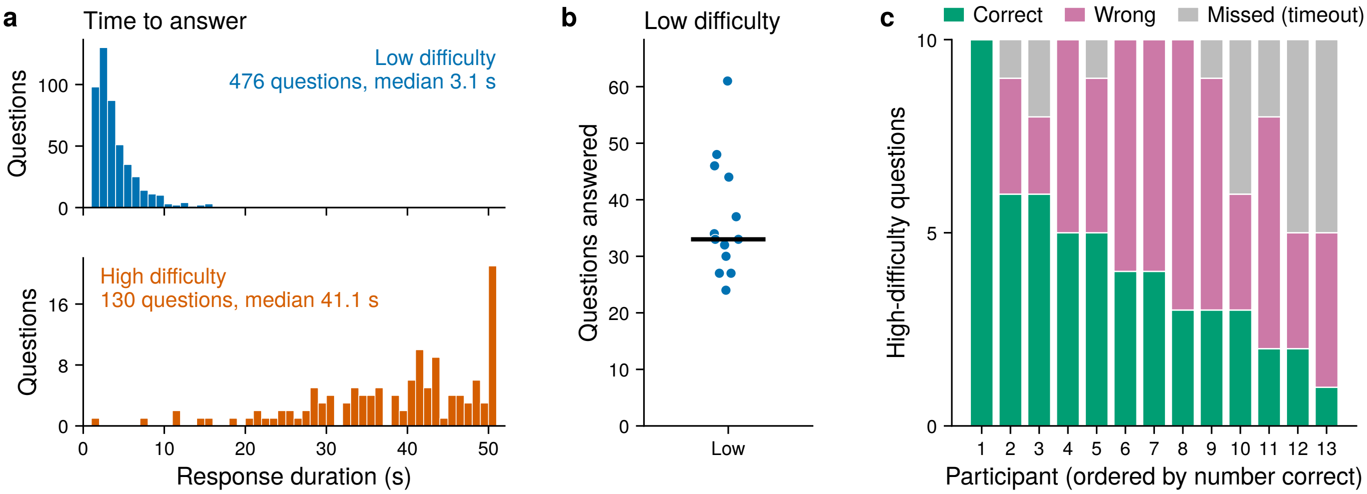


**Figure S7. Structure of the two tasks at the level of single questions.** **a**, Time to answer for the 476 low-difficulty questions (top; median 3.1 s) and the 130 high-difficulty questions (bottom; median 41.1 s). The bar at 50 s holds the questions that reached the time limit. **b**, Number of low-difficulty questions answered by each participant; the line is the median (33). **c**, Outcome of the ten high-difficulty questions of each participant, ordered by the number of correct answers.

**Table S6. Candidate windows for the resting reference.** For each window, the median over the 26 recordings of the absolute slope of tonic EDA and of pulse rate within the window. The rank score combines the two slopes with equal weight (lower is better); the two best windows tied, and the tie was resolved by the continuous drift measure in the last column. The window was fixed before any task contrast was calculated.

| Candidate window | Recordings | Median $\lvert$EDA slope$\rvert$ (µS $min^{-1}$) | Median $\lvert$pulse-rate slope$\rvert$ (bpm $min^{-1}$) | Rank score | Drift tie-break |
|---|---|---|---|---|---|
| 120 to 180 s after start of rest (selected) | 26 | 0.209 | 6.80 | 0.606 | 0.842 |
| Last 60 s of rest | 26 | 0.206 | 7.41 | 0.606 | 0.882 |
| 90 to 150 s after start of rest | 26 | 0.352 | 5.56 | 0.630 | 0.984 |
| 120 to 60 s before start of task | 26 | 0.313 | 7.02 | 0.659 | 1.028 |

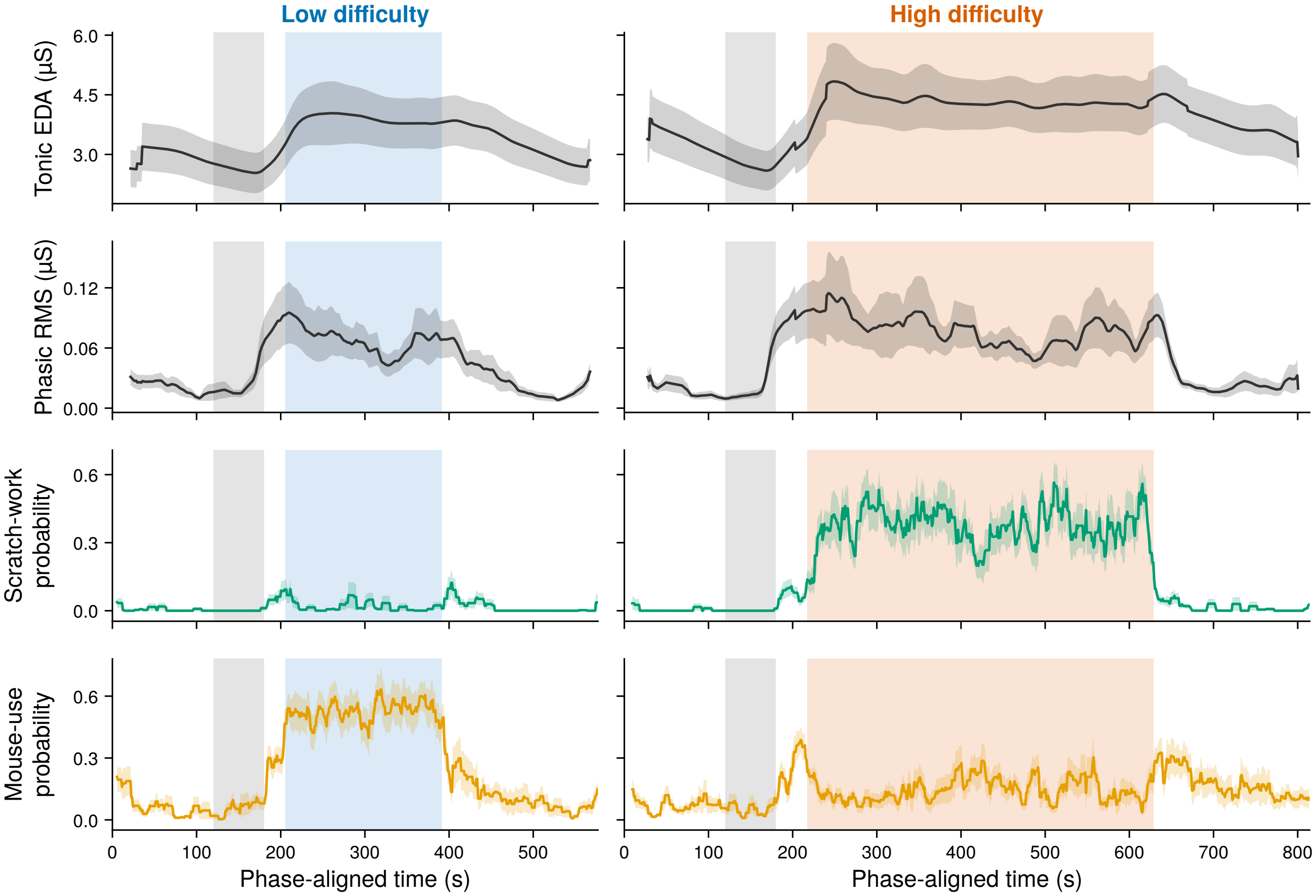



**Figure S8. Cohort time courses of EDA and behavior.** Low-difficulty (left) and high-difficulty (right) recordings. From top to bottom: tonic EDA and the root mean square (RMS) of phasic EDA in 30 s windows stepped by 5 s (13 participants), and the scratch-work and mouse-use probabilities (class probabilities of writing and of mouse use) in 10 s bins (12 participants). Lines are means over participants and bands are $\pm 1$ s.e.m. Each phase and each gap between phases was mapped to its median duration in that task; points require data from at least 80% of the cohort. Gray shading, resting reference window; blue or orange shading, task.

**Table S7. Mean class probabilities by task and phase.** Mean $\pm$ s.e.m. over participants, with the number of participants in parentheses. Probabilities were averaged over all valid samples of a phase. The probability of writing is the scratch-work probability of the main text. For one participant the idle probability was calculated as one minus the other two probabilities.

| Task | Phase | Idle | Mouse use | Writing (scratch work) |
| --- | --- | ---: | ---: | ---: |
| Low | Rest | 0.927 ± 0.019 (12) | 0.066 ± 0.018 (12) | 0.005 ± 0.002 (12) |
| Low | Task | 0.454 ± 0.067 (12) | 0.526 ± 0.068 (12) | 0.020 ± 0.009 (12) |
| Low | Recovery | 0.869 ± 0.033 (12) | 0.112 ± 0.032 (12) | 0.017 ± 0.007 (12) |
| High | Rest | 0.921 ± 0.017 (12) | 0.073 ± 0.017 (12) | 0.004 ± 0.002 (12) |
| High | Task | 0.477 ± 0.027 (12) | 0.145 ± 0.027 (12) | 0.375 ± 0.029 (12) |
| High | Recovery | 0.815 ± 0.051 (12) | 0.169 ± 0.048 (12) | 0.014 ± 0.005 (12) |

### S5 Detection of skin conductance responses and pulse peaks

#### S5.1 Comparison of the SCR detector with NeuroKit2

The SCR detector of this study (Experimental Section) measures the amplitude of a candidate response from the nearest preceding trough to the peak, relates it to the local noise and applies criteria for the shape of the response, so that small fluctuations of the phasic signal are not counted. We compared it with the peak detection of NeuroKit2 [S2] (version 0.2.12, `eda_findpeaks` with the method “neurokit” and its default relative amplitude threshold of 0.10). Both methods used the same phasic EDA after low-pass smoothing at 0.5 Hz, at 50 Hz and within continuous valid segments. Over the 26 recordings NeuroKit2 detected 1,874 events. In the 24 recordings for which the event lists of both methods are available, the detector of this study accepted 854 events and NeuroKit2 1,795, which is 52% fewer; it accepted fewer events in 18 of the 24 recordings, and 807 of its 854 events (94.5%) coincided with a NeuroKit2 peak at the same sample. Before the start of the task, where the phasic signal fluctuates little, it accepted 185 events against 441. The comparison describes how selective the detector is. The counts per recording are in the source data.

Figure S9 shows two full-length recordings. In the first, a low-difficulty recording (Fig. S9a), the detector of this study kept 13 of the 101 NeuroKit2 detections; NeuroKit2 marked 59 peaks before the start of the task, and the detector of this study kept none of them. In the second, a high-difficulty recording (Fig. S9b), it kept 15 of 48 NeuroKit2 detections, among them the prominent peaks around the task.

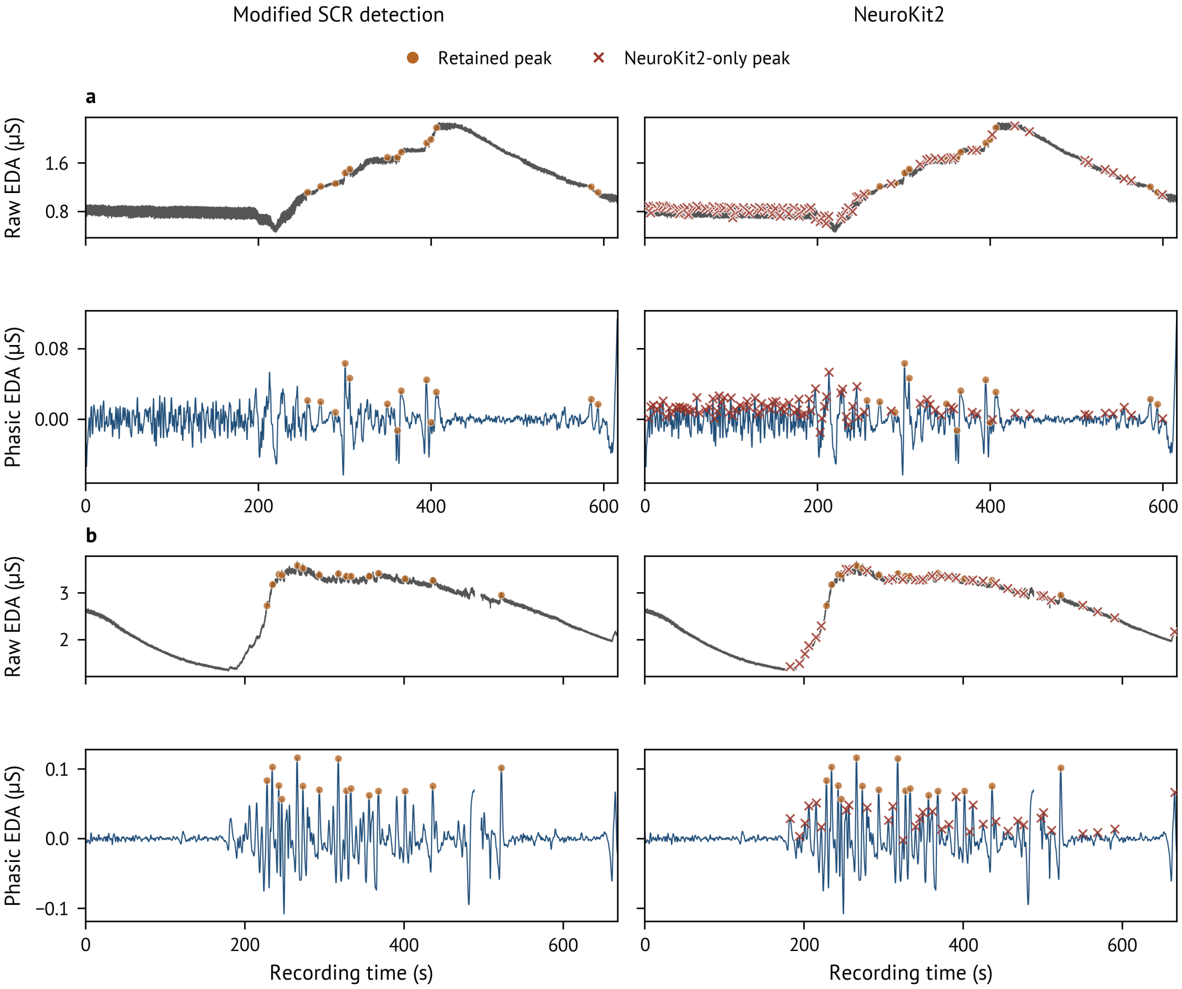


**Figure S9. Comparison of the SCR detector of this study with NeuroKit2 in two full-length recordings.** Left column, detections of this study (modified SCR detection); right column, detections of NeuroKit2; both on the same phasic EDA, low-pass filtered at 0.5 Hz. In **a** (low-difficulty recording) and **b** (high-difficulty recording) the detection times are marked on the raw EDA (upper trace) and on the smoothed phasic EDA (lower trace). Circles, peaks retained by both methods; crosses, peaks detected only by NeuroKit2. The detector of this study requires a rise time of 0.5 to 5 s, an amplitude from onset to peak of at least twice the local noise estimate, and a relative prominence of 7.5% or a falling shape. It retained 13 of 101 NeuroKit2 detections in **a** and 15 of 48 in **b**.

#### S5.2 Refinement of pulse peaks within a pulse wave

A PPG pulse often has two crests, the systolic peak and a later reflected wave. When the later crest is the taller one, a peak detector may place the peak there, about 200 ms late. The beat is still detected, but its time is shifted, and so are the measures of pulse shape that are taken from the peak: rise time, fall time, pulse width and amplitude. A detector that switches between the two crests from beat to beat adds variability that can be mistaken for a physiological change.

The PPG pipeline of this study therefore includes a peak refinement (Experimental Section): when a detected peak fails the screening of its slopes and troughs, the pipeline can accept another local maximum of the same pulse wave. In the 22 recordings with PPG from the module (11 participants, 264.7 min), it replaced 91 of 20,184 peaks, and 96.9% of the recording time was covered by usable pulse intervals (Table S15).

To evaluate the refinement by itself, we applied the same rule after two published detectors, that of Elgendi et al. [S3] with a minimum spacing of 300 ms and MSPTDfast, version 2 [S4] (`ppg_findpeaks` with the method “msptdfastv2” in NeuroKit2). Within each detected pulse wave the rule moves the peak to an earlier local maximum, provided that the order of the peaks and the minimum spacing are preserved; it neither adds nor removes peaks. The data were two public data sets with a simultaneous electrocardiogram (ECG): the wrist blood volume pulse (BVP) of WESAD [S5] (15 participants) and the distal green finger PPG of the Pulse Transit Time PPG Dataset, version 1.1.0, from PhysioNet [S6, S7] (22 participants, 66 recordings). The rule moved 1.5% of the peaks in WESAD and 0.6% in the PhysioNet data and changed the usable coverage by no more than 0.02 percentage points (Table S15 and Fig. S10). Table S15 also lists HeartPy [S8], run in its standard form on the same filtered signal.

*Matching to ECG beats.* Beats were matched one to one within $\pm 150$ ms of each R peak of the ECG, in 787 scored windows of WESAD (28,226 R peaks) and 861 of the PhysioNet data (34,535 R peaks). The delay between ECG and PPG was estimated from segments that were not scored, the flanks of each block in WESAD and the first and last 45 s of each recording in the PhysioNet data, interpolated to the scored windows and applied equally before and after refinement. The refinement raised the F1 score of beat matching for both detectors on both data sets (Fig. S11 and Table S16): by 0.68 and 0.63 percentage points on WESAD (95% confidence intervals from 20,000 paired bootstrap resamples of participants, 0.36 to 1.02 and 0.34 to 0.93) and by 0.39 percentage points on the PhysioNet data (0.13 to 0.85 and 0.13 to 0.83). Newly matched beats outnumbered lost beats by more than six to one. MSPTDfast with refinement reached an F1 score of 75.77% on WESAD, the highest of the detectors tested.

*Pulse morphology.* Pulse landmarks were marked on 56 pulses of the PhysioNet data by the AI assistant Codex, which had no access to the detector outputs, and were checked by an author; 44 pulses had usable landmarks, 23 in which the peak had been moved and 21 sampled at random during seated rest. On the reviewed pulses in which the peak moved, the error of the rise and fall times fell from 191 to 38 ms for the detector of Elgendi et al. ($n = 23$) and from 190 to 28 ms for MSPTDfast ($n = 22$), and the error of the width at half height fell from 15.1 to 7.9 ms and to 5.8 ms (Figs. S11 to S13 and Table S16). After refinement the detected peak lay within 30 ms of the reviewed peak in 12 of 23 pulses for each detector, against 1 of 23 before. This comparison does not depend on the timing of the ECG.

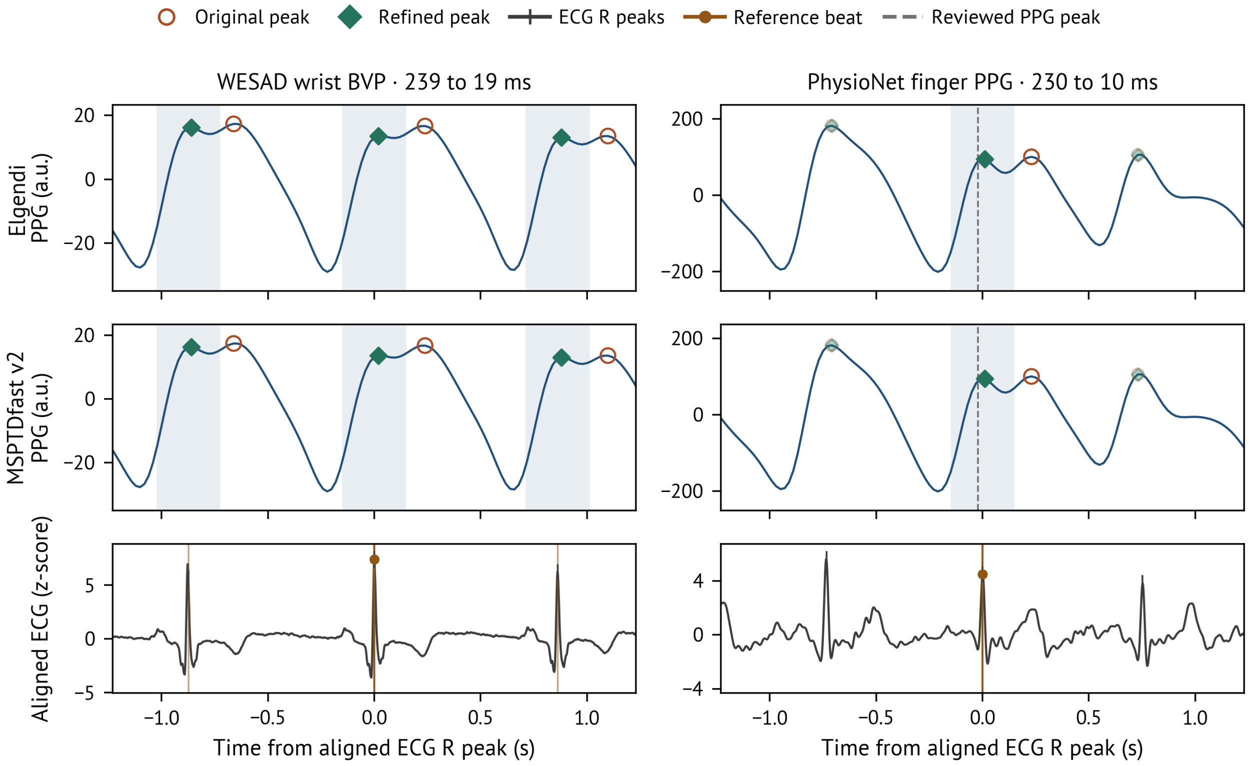


**Figure S10. Examples of peak refinement within a pulse wave.** Left, wrist BVP from WESAD; right, finger PPG from the Pulse Transit Time PPG Dataset of PhysioNet. Top and middle rows, the PPG with the peaks of the detector of Elgendi et al. and of MSPTDfast, version 2, before refinement (open circles) and after it (diamonds). Bottom row, the aligned ECG; the shaded bands mark $\pm 150$ ms around the R peaks, and the dashed line in the right column marks the reviewed PPG peak.

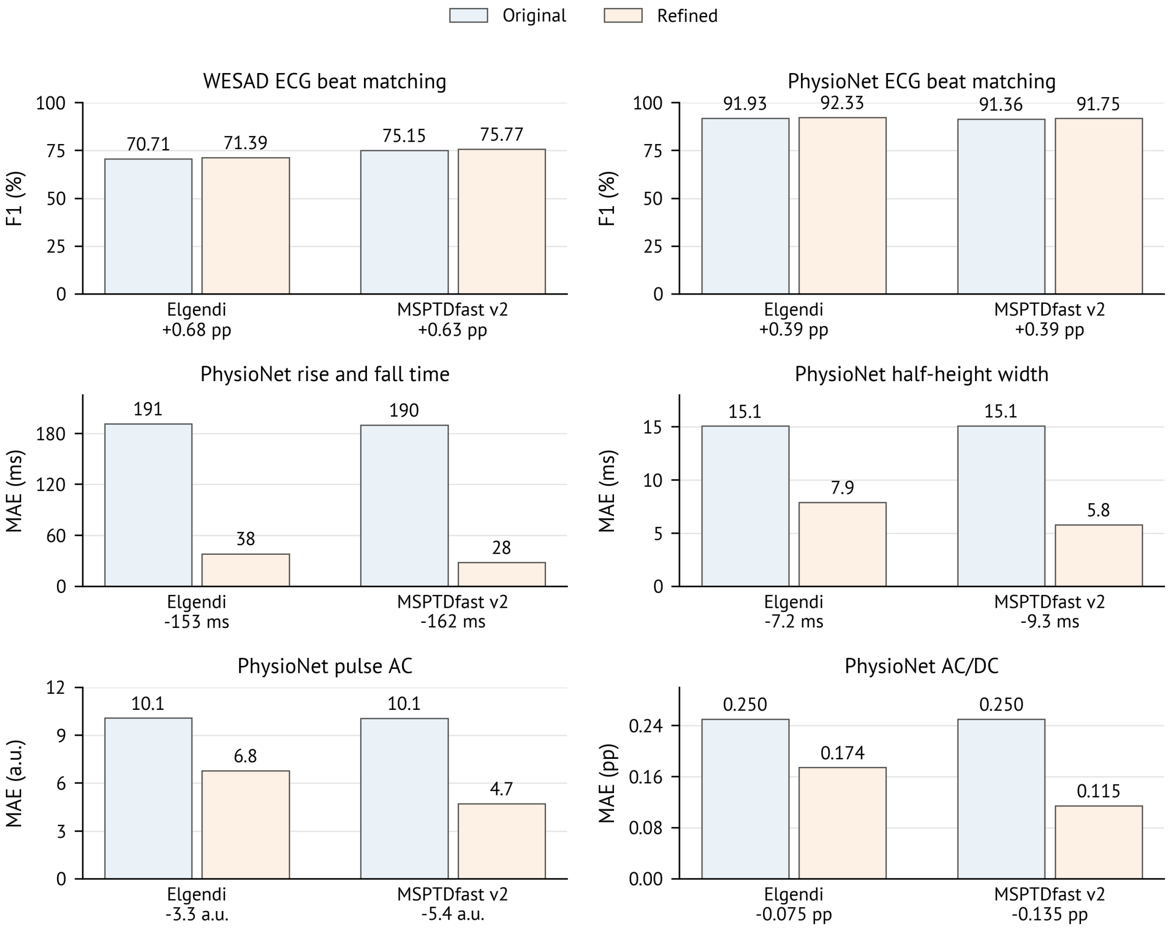


**Figure S11. Effect of peak refinement on beat matching and on pulse morphology.** Original (blue) and refined (orange) values for the two detectors. Top row, F1 score of matching to ECG beats within $\pm 150$ ms in WESAD (left) and in the PhysioNet data (right). Middle and bottom rows, mean absolute error (MAE) against the reviewed landmarks of the PhysioNet pulses for rise and fall time, width at half height, pulse amplitude (AC) and AC/DC. The change is given under each pair of bars. pp, percentage points; a.u., arbitrary units.

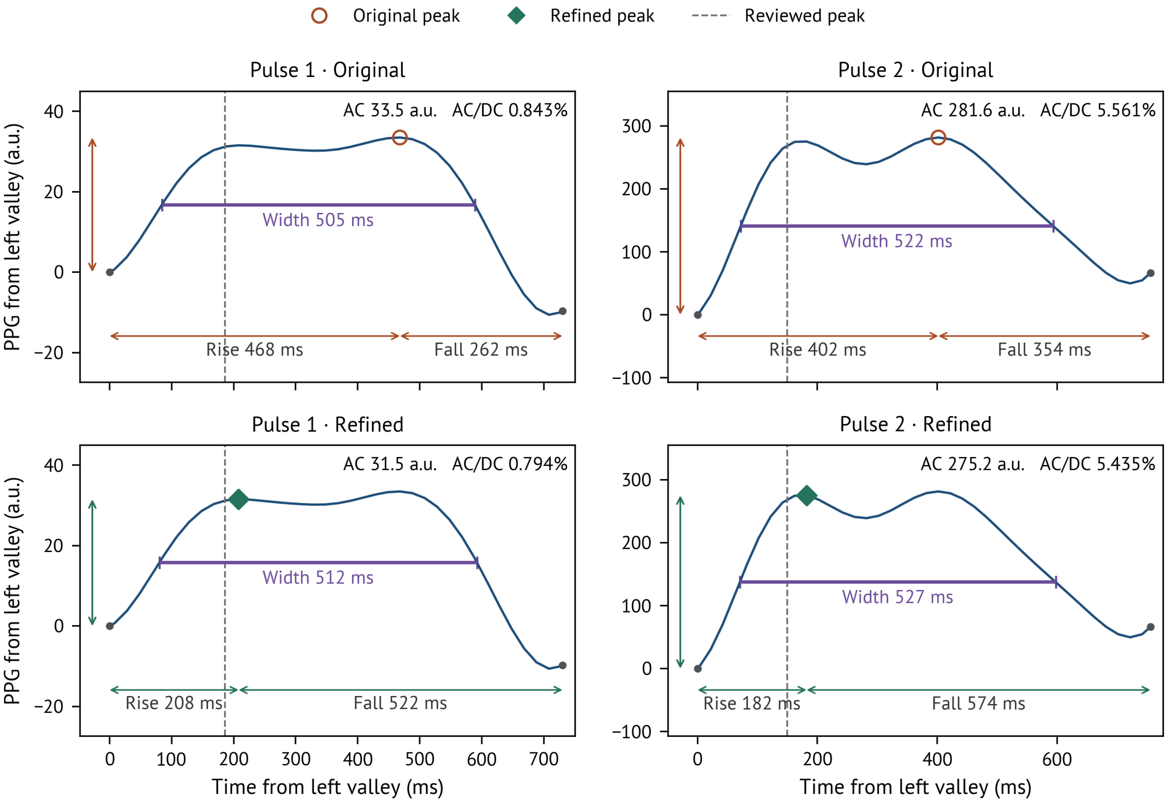


**Figure S12. Morphology landmarks on two reviewed pulses.** Two pulses of the PhysioNet data before (top) and after (bottom) refinement. Dashed line, reviewed systolic peak. Arrows, rise time, fall time and pulse amplitude (AC); horizontal bar, width at half height.

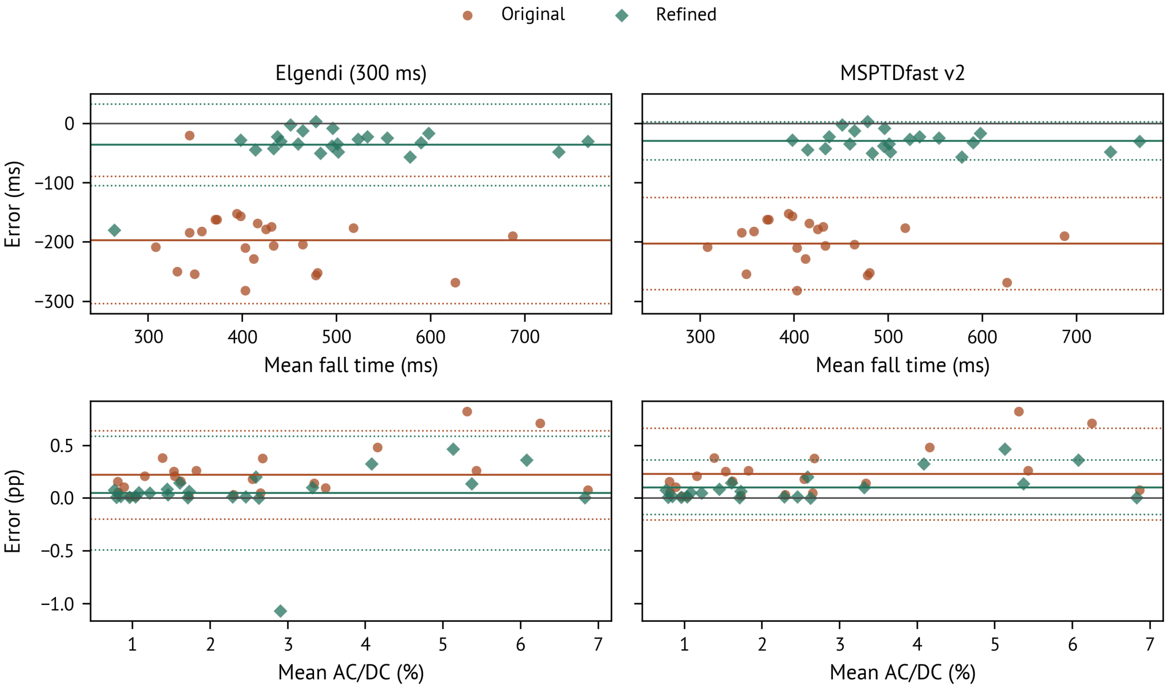


**Figure S13. Agreement with the reviewed landmarks.** Bland–Altman plots of the error against the reviewed landmarks for fall time (top) and AC/DC (bottom), for the detector of Elgendi et al. (left) and MSPTDfast (right), before refinement (circles) and after it (diamonds). Solid lines, mean bias; dotted lines, bias ± 1.96 s.d.

### S6 Cohort time courses of the PPG measures

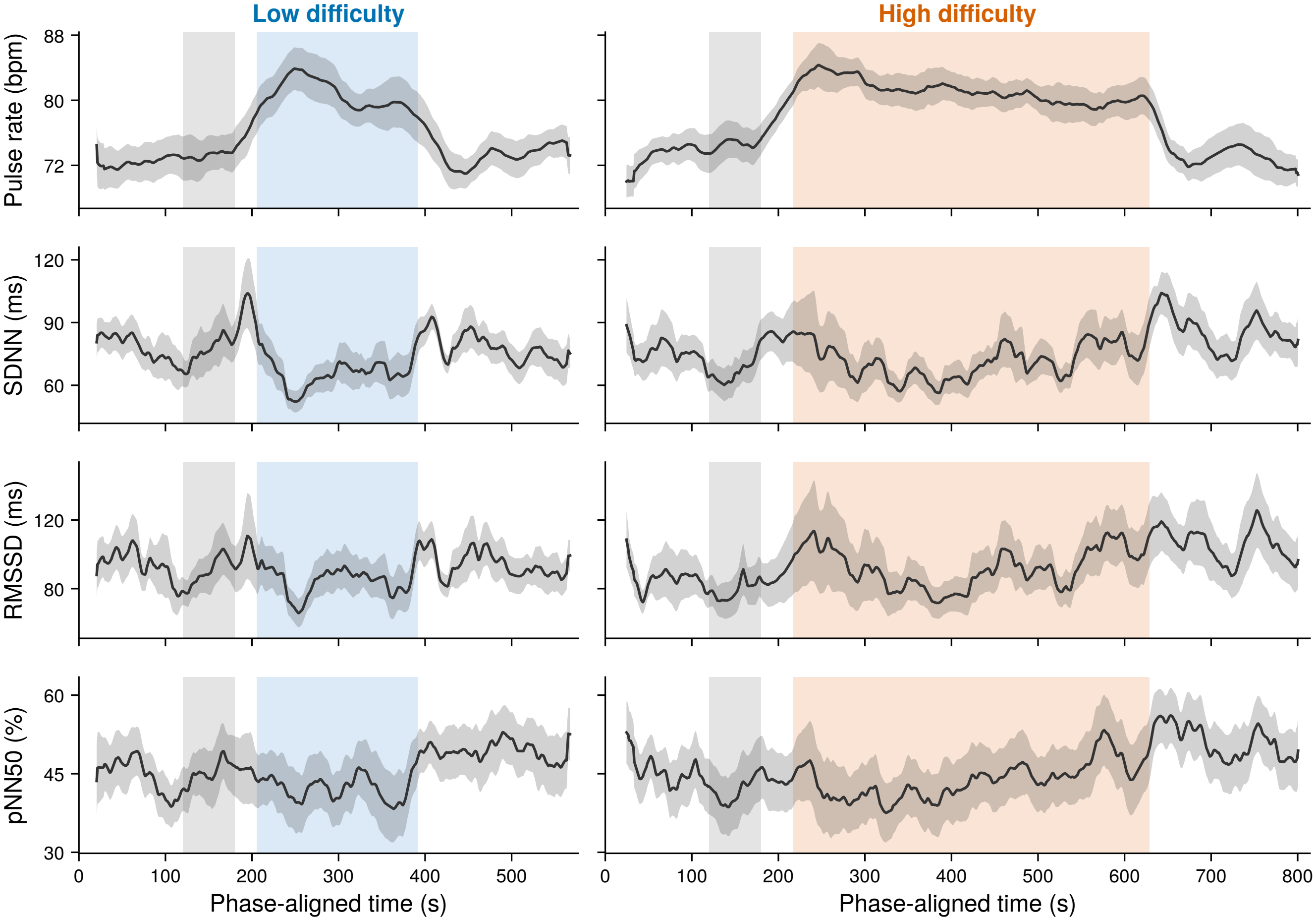



**Figure S14. Cohort time courses of pulse rate and pulse-interval variability.** From top to bottom: pulse rate, SDNN, the root mean square of successive differences (RMSSD) and the percentage of successive intervals that differ by more than 50 ms (pNN50), in 30 s windows stepped by 5 s. Means $\pm 1$ s.e.m. over up to 13 participants. Phase mapping, shading and coverage as in Fig. S8. The variability measures in such short windows are descriptive.

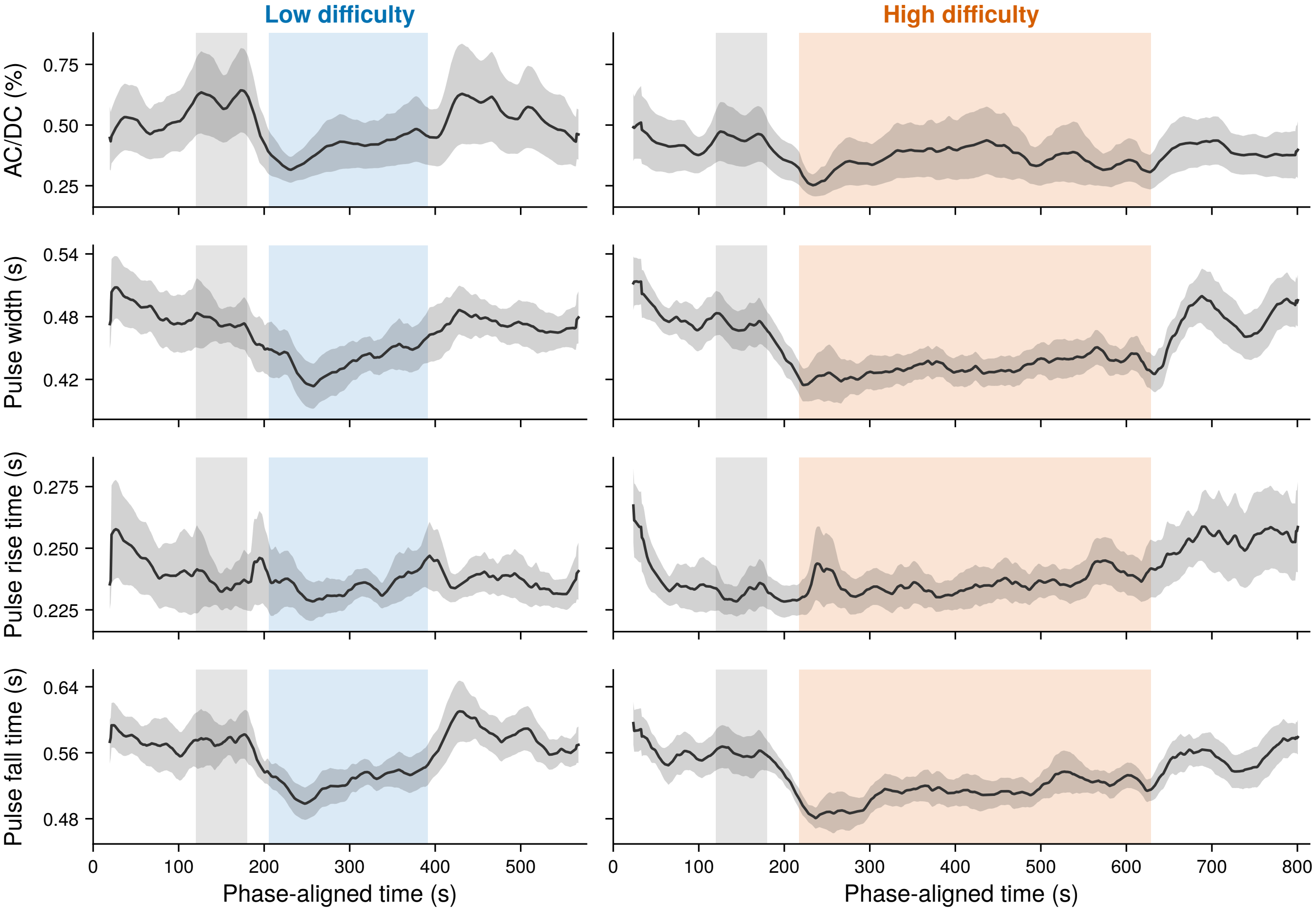


**Figure S15. Cohort time courses of pulse morphology.** From top to bottom: AC/DC, pulse width at half height, rise time and fall time, in 30 s windows stepped by 5 s; each window needs at least three complete pulses. Means $\pm 1$ s.e.m. over 11 participants. Phase mapping, shading and coverage as in Fig. S8.

### S7 Statistical tables

Tables S8 and S9 give the comparisons of the main text, which refer each task to the resting reference shared by the two recordings of a participant. Tables S10 and S11 repeat them with the resting reference of each recording. In all four tables, $P$ is from a two-sided exact Wilcoxon signed-rank test, $q$ is the Benjamini–Hochberg adjusted value within the table, and $r_{rb}$ is the paired rank-biserial correlation.

**Table S8. High against low difficulty, shared resting reference.** Low and High are means over the $n$ participants with both values. Ratings, performance accuracy, the scratch-work probability, SCR rate and SCR amplitude are task values; the other endpoints are changes from the resting reference. The difference is high minus low, with a percentile 95% confidence interval from 20,000 bootstrap resamples of participant pairs. pp, percentage points. [a]The stress rating was tested separately and is not part of the 12 endpoints over which $q$ was calculated.

| Endpoint | $n$ | Low | High | Difference (95% CI) | $r_{rb}$ | $P$ | $q$ |
|---|---|---|---|---|---|---|---|
| Perceived stress (1 to 10)[a] | 12 | 2.75 | 5.75 | 3.00 (1.83 to 4.25) | 1.00 | 0.0020 | – |
| Perceived difficulty (1 to 10) | 12 | 2.75 | 7.42 | 4.67 (3.42 to 5.92) | 1.00 | 0.00049 | 0.0015 |
| Performance accuracy (%; difference in pp) | 13 | 96.0 | 41.5 | −54.5 (−65.9 to −41.6) | −1.00 | 0.00049 | 0.0015 |
| Mental effort (1 to 10) | 12 | 2.92 | 6.83 | 3.92 (2.92 to 4.92) | 1.00 | 0.00049 | 0.0015 |
| Scratch-work probability | 12 | 0.0173 | 0.379 | 0.362 (0.311 to 0.415) | 1.00 | 0.00049 | 0.0015 |
| Tonic EDA change (µS) | 13 | 1.22 | 1.69 | 0.472 (0.0184 to 0.964) | 0.52 | 0.110 | 0.264 |
| Phasic EDA RMS change (µS) | 13 | 0.0524 | 0.0647 | 0.0124 (−0.0109 to 0.0338) | 0.36 | 0.273 | 0.410 |
| SCR rate (per min) | 13 | 5.06 | 4.42 | −0.64 (−1.87 to 0.595) | −0.19 | 0.588 | 0.641 |
| Median SCR amplitude (µS) | 11 | 0.182 | 0.217 | 0.0344 (−0.0462 to 0.0999) | 0.48 | 0.175 | 0.300 |
| Pulse rate change (bpm) | 13 | 6.95 | 7.09 | 0.139 (−2.50 to 2.73) | 0.03 | 0.946 | 0.946 |
| SDNN change (ms) | 13 | −6.86 | −0.202 | 6.66 (−1.90 to 18.1) | 0.27 | 0.414 | 0.497 |
| PPG AC/DC change (pp) | 11 | −0.128 | −0.176 | −0.0473 (−0.0963 to 0.00472) | −0.52 | 0.147 | 0.295 |
| Pulse fall time change (s) | 11 | −0.0442 | −0.0563 | −0.0121 (−0.0366 to 0.0125) | −0.30 | 0.413 | 0.497 |

**Table S9. Task against rest, shared resting reference.** Rest and task values are means over the $n$ participants with both. Up/down, number of participants whose value rose or fell. For the SCR measures, the full rest period was used when the reference window held too few events.

| Measure | Task | $n$ | Rest | Task value | Change | Up/down | $r_{rb}$ | $P$ | $q$ |
|---|---|---|---|---|---|---|---|---|---|
| Tonic EDA (µS) | Low | 13 | 2.65 | 3.87 | 1.22 | 11/2 | 0.89 | 0.0024 | 0.0065 |
| | High | 13 | 2.65 | 4.34 | 1.69 | 12/1 | 0.93 | 0.0012 | 0.0065 |
| Phasic EDA RMS (µS) | Low | 13 | 0.0193 | 0.0717 | 0.0524 | 11/2 | 0.91 | 0.0017 | 0.0065 |
| | High | 13 | 0.0193 | 0.084 | 0.0647 | 12/1 | 0.91 | 0.0017 | 0.0065 |
| SCR rate (per min) | Low | 13 | 1.71 | 5.06 | 3.35 | 11/1 | 0.95 | 0.0015 | 0.0065 |
| | High | 13 | 1.71 | 4.42 | 2.71 | 11/1 | 0.79 | 0.012 | 0.020 |
| Median SCR amplitude (µS) | Low | 7 | 0.184 | 0.225 | 0.0415 | 5/2 | 0.29 | 0.578 | 0.588 |
| | High | 7 | 0.184 | 0.236 | 0.0522 | 6/1 | 0.64 | 0.156 | 0.192 |
| Pulse rate (bpm) | Low | 13 | 74.0 | 81.0 | 6.95 | 11/2 | 0.89 | 0.0024 | 0.0065 |
| | High | 13 | 74.0 | 81.1 | 7.09 | 11/2 | 0.87 | 0.0034 | 0.0068 |
| SDNN (ms) | Low | 13 | 71.3 | 64.4 | −6.86 | 4/9 | −0.34 | 0.305 | 0.349 |
| | High | 13 | 71.3 | 71.1 | −0.202 | 4/9 | −0.19 | 0.588 | 0.588 |
| PPG AC/DC (%; change in pp) | Low | 11 | 0.536 | 0.408 | −0.128 | 3/8 | −0.70 | 0.042 | 0.061 |
| | High | 11 | 0.536 | 0.36 | −0.176 | 1/10 | −0.94 | 0.0029 | 0.0067 |
| Pulse fall time (s) | Low | 11 | 0.568 | 0.523 | −0.0442 | 2/9 | −0.67 | 0.054 | 0.072 |
| | High | 11 | 0.568 | 0.511 | −0.0563 | 1/10 | −0.85 | 0.0098 | 0.017 |

**Table S10. High against low difficulty, resting reference of each recording.** As Table S8.

| Endpoint | $n$ | Low | High | Difference (95% CI) | $r_{rb}$ | $P$ | $q$ |
|---|---|---|---|---|---|---|---|
| Perceived stress (1 to 10)[a] | 12 | 2.75 | 5.75 | 3.00 (1.83 to 4.25) | 1.00 | 0.0020 | – |
| Perceived difficulty (1 to 10) | 12 | 2.75 | 7.42 | 4.67 (3.42 to 5.92) | 1.00 | 0.00049 | 0.0015 |
| Performance accuracy (%; difference in pp) | 13 | 96.0 | 41.5 | −54.5 (−65.9 to −41.6) | −1.00 | 0.00049 | 0.0015 |
| Mental effort (1 to 10) | 12 | 2.92 | 6.83 | 3.92 (2.92 to 4.92) | 1.00 | 0.00049 | 0.0015 |
| Scratch-work probability | 12 | 0.0173 | 0.379 | 0.362 (0.311 to 0.415) | 1.00 | 0.00049 | 0.0015 |
| Tonic EDA change (µS) | 13 | 1.26 | 1.65 | 0.395 (−0.0778 to 0.844) | 0.54 | 0.094 | 0.162 |
| Phasic EDA RMS change (µS) | 13 | 0.0488 | 0.0683 | 0.0195 (−0.00267 to 0.0401) | 0.56 | 0.080 | 0.161 |
| SCR rate (per min) | 13 | 5.06 | 4.42 | −0.64 (−1.87 to 0.595) | −0.19 | 0.588 | 0.641 |
| Median SCR amplitude (µS) | 11 | 0.182 | 0.217 | 0.0344 (−0.0462 to 0.0999) | 0.48 | 0.175 | 0.262 |
| Pulse rate change (bpm) | 13 | 7.77 | 6.27 | −1.50 (−4.37 to 1.30) | −0.27 | 0.414 | 0.552 |
| SDNN change (ms) | 13 | −13.5 | 6.40 | 19.9 (−1.28 to 43.4) | 0.58 | 0.068 | 0.161 |
| PPG AC/DC change (pp) | 11 | −0.208 | −0.0966 | 0.111 (−0.0279 to 0.281) | 0.21 | 0.577 | 0.641 |
| Pulse fall time change (s) | 11 | −0.0504 | −0.0501 | 0.000363 (−0.0277 to 0.0261) | 0.06 | 0.898 | 0.898 |

**Table S11. Task against rest, resting reference of each recording.** As Table S9.

| Measure | Task | $n$ | Rest | Task value | Change | Up/down | $r_{rb}$ | $P$ | $q$ |
|---|---|---|---|---|---|---|---|---|---|
| Tonic EDA (µS) | Low | 13 | 2.61 | 3.87 | 1.26 | 11/2 | 0.93 | 0.0012 | 0.0052 |
| | High | 13 | 2.69 | 4.34 | 1.65 | 12/1 | 0.96 | 0.00073 | 0.0052 |
| Phasic EDA RMS (µS) | Low | 13 | 0.0229 | 0.0717 | 0.0488 | 11/2 | 0.78 | 0.010 | 0.017 |
| | High | 13 | 0.0157 | 0.084 | 0.0683 | 13/0 | 1.00 | 0.00024 | 0.0039 |
| SCR rate (per min) | Low | 13 | 2.29 | 5.06 | 2.78 | 11/1 | 0.82 | 0.0093 | 0.016 |
| | High | 13 | 1.14 | 4.42 | 3.29 | 11/1 | 0.95 | 0.0015 | 0.0052 |
| Median SCR amplitude (µS) | Low | 9 | 0.166 | 0.21 | 0.0448 | 5/4 | 0.42 | 0.301 | 0.321 |
| | High | 8 | 0.198 | 0.237 | 0.0385 | 7/1 | 0.78 | 0.055 | 0.073 |
| Pulse rate (bpm) | Low | 13 | 73.2 | 81.0 | 7.77 | 11/2 | 0.91 | 0.0017 | 0.0052 |
| | High | 13 | 74.8 | 81.1 | 6.27 | 10/3 | 0.80 | 0.0081 | 0.016 |
| SDNN (ms) | Low | 13 | 77.9 | 64.4 | −13.5 | 5/8 | −0.47 | 0.146 | 0.167 |
| | High | 13 | 64.7 | 71.1 | 6.40 | 7/6 | 0.16 | 0.635 | 0.635 |
| PPG AC/DC (%; change in pp) | Low | 11 | 0.615 | 0.408 | −0.208 | 3/8 | −0.64 | 0.067 | 0.083 |
| | High | 11 | 0.457 | 0.36 | −0.0966 | 1/10 | −0.94 | 0.0029 | 0.0067 |
| Pulse fall time (s) | Low | 11 | 0.574 | 0.523 | −0.0504 | 2/9 | −0.67 | 0.054 | 0.073 |
| | High | 11 | 0.561 | 0.511 | −0.0501 | 1/10 | −0.97 | 0.0020 | 0.0052 |

### S8 Exploratory associations

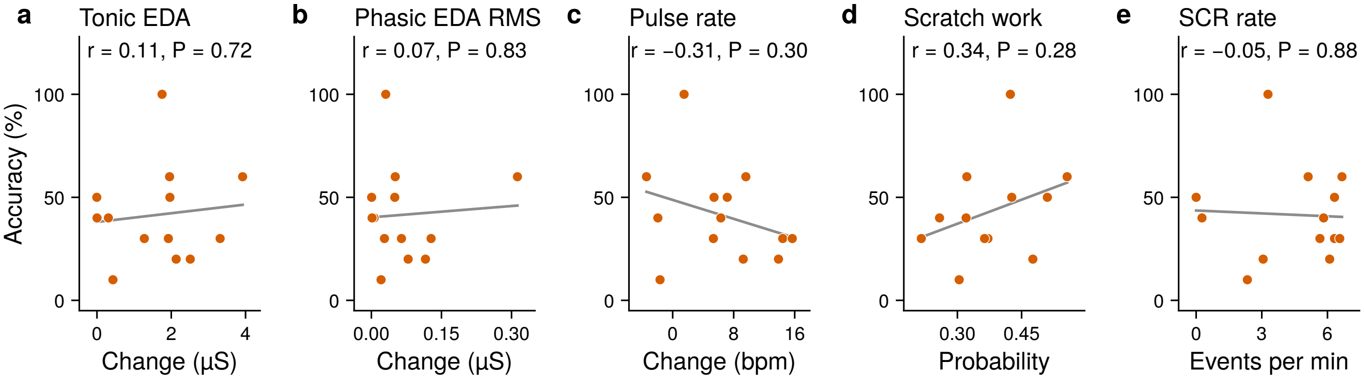



**Figure S16. Performance accuracy in the high-difficulty task against physiology and behavior.** Each dot is one participant. **a–c**, Changes from the resting reference of the recording in tonic EDA (**a**), phasic EDA RMS (**b**) and pulse rate (**c**). **d**, Scratch-work probability. **e**, SCR rate. Lines are least-squares fits; $r$ is the Pearson correlation with its unadjusted two-sided $P$ value ($n = 13$; $n = 12$ in **d**).

**Table S12. Correlations between physiological measures and ratings.** Pearson correlations across participants between six physiological measures (tonic EDA, phasic EDA RMS, SCR rate, pulse rate, SDNN and AC/DC) and the two ratings, within each task and for the differences between tasks (36 tests per resting reference). The three associations with the smallest $P$ values are listed for each reference; $q$ is adjusted over the 36 tests. No association had $q < 0.05$. The full list is in the source data.

| Reference | Tests | Strongest associations | $n$ | $r$ | $P$ | $q$ |
| --- | ---: | --- | ---: | ---: | ---: | ---: |
| Shared | 36 | SDNN and perceived difficulty, high-difficulty task | 12 | −0.53 | 0.076 | 0.90 |
| | | Tonic EDA and mental effort, difference between tasks | 12 | 0.46 | 0.131 | 0.90 |
| | | Pulse rate and perceived difficulty, difference between tasks | 12 | −0.44 | 0.149 | 0.90 |
| Recording-specific | 36 | SDNN and perceived difficulty, high-difficulty task | 12 | −0.43 | 0.160 | 0.98 |
| | | PPG AC/DC and mental effort, high-difficulty task | 10 | 0.45 | 0.188 | 0.98 |
| | | SDNN and mental effort, difference between tasks | 12 | 0.40 | 0.192 | 0.98 |

**Table S13. Physiology in the last 5 s before the answer, by outcome, in the high-difficulty task.** Mean within-participant difference between questions that were then answered correctly and those answered wrongly or missed, with exact two-sided sign-flip tests. Participants needed at least one usable question for each outcome.

| Measure, last 5 s before the answer | Participants | Correct minus wrong or missed | $P$ |
| --- | ---: | ---: | ---: |
| Tonic EDA (μS) | 12 | 0.126 | 0.557 |
| Phasic EDA RMS (μS) | 12 | 0.00493 | 0.631 |
| Pulse rate (bpm) | 12 | 2.13 | 0.158 |

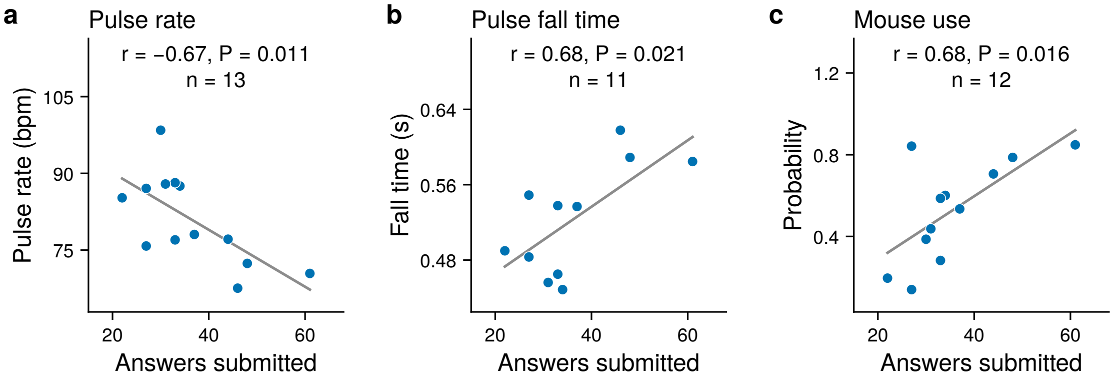


**Figure S17. Number of answers in the low-difficulty task against pulse and behavior.** Each dot is one participant; the horizontal axis is the number of answers submitted in the three minutes of the task. **a**, Pulse rate during the task. **b**, Pulse fall time during the task. **c**, Mouse-use probability during the task. Lines are least-squares fits; $r$ is the Pearson correlation with its unadjusted two-sided $P$ value.

**Table S14. Number of answers in the low-difficulty task against the measures of the same task.** Correlations across participants between the number of answers submitted (median 33; range 22 to 61) and the stress rating, the behavior probabilities and the physiological measures during the task (task values). $P$ is two-sided; for the Spearman correlation it is from 100,000 permutations. $q$ is the Benjamini–Hochberg adjusted value of the Pearson $P$ over the 11 measures. The number of answers was not related to performance accuracy in the high-difficulty task (Pearson $r = 0.38$, $P = 0.20$; Spearman $\rho = 0.03$; $n = 13$).

| Measure during the low-difficulty task | $n$ | Pearson $r$ (95% CI) | $P$ | $q$ | Spearman $\rho$ | $P$ |
|---|---|---|---|---|---|---|
| Stress rating (1 to 10) | 13 | 0.16 (−0.43 to 0.65) | 0.605 | 0.606 | 0.15 | 0.625 |
| Scratch-work probability | 12 | −0.39 (−0.79 to 0.24) | 0.212 | 0.466 | −0.03 | 0.924 |
| Mouse-use probability | 12 | 0.68 (0.17 to 0.90) | 0.016 | 0.078 | 0.65 | 0.026 |
| Tonic EDA (µS) | 13 | −0.20 (−0.67 to 0.40) | 0.521 | 0.606 | −0.20 | 0.516 |
| Phasic EDA RMS (µS) | 13 | −0.32 (−0.74 to 0.28) | 0.281 | 0.515 | −0.21 | 0.488 |
| SCR rate (per min) | 13 | 0.21 (−0.39 to 0.68) | 0.493 | 0.606 | 0.26 | 0.391 |
| Median SCR amplitude (µS) | 12 | −0.48 (−0.83 to 0.13) | 0.114 | 0.315 | −0.48 | 0.119 |
| Pulse rate (bpm) | 13 | −0.67 (−0.89 to −0.20) | 0.011 | 0.078 | −0.57 | 0.046 |
| SDNN (ms) | 13 | 0.16 (−0.43 to 0.65) | 0.606 | 0.606 | 0.14 | 0.653 |
| PPG AC/DC (%) | 11 | 0.20 (−0.46 to 0.71) | 0.565 | 0.606 | 0.46 | 0.157 |
| Pulse fall time (s) | 11 | 0.68 (0.14 to 0.91) | 0.021 | 0.078 | 0.50 | 0.117 |

### S9 Tables of the peak-refinement benchmark

**Table S15. Detector outputs on full recordings.** Number of detected peaks, number of peaks moved by the refinement within a pulse wave, and share of the recording time covered by usable pulse intervals (375 to 1500 ms within one phase), for the recordings of this study with PPG from the module and for the two public data sets. For the detectors of Elgendi et al. [S3] and MSPTDfast [S4], coverage is given before and after refinement. HeartPy [S8] was run in its standard form. The pipeline of this study is the detector of Elgendi et al. with the screening and refinement of the Experimental Section.

| Data set | Recordings | Duration (min) | Detector | Peaks | Peaks moved | Usable interval time (%) |
| --- | ---: | ---: | --- | ---: | ---: | ---: |
| This study, wearable | 22 | 264.7 | Elgendi et al. | 20,194 | 91 | 98.66 / 98.66 |
| | | | MSPTDfast v2 | 20,111 | 90 | 98.63 / 98.64 |
| | | | HeartPy | 19,534 | – | 93.84 |
| | | | Pipeline of this study | 20,184 | 91 | 96.88 |
| WESAD, wrist | 15 | 1,447.8 | Elgendi et al. | 95,768 | 1,473 | 86.81 / 86.80 |
| | | | MSPTDfast v2 | 101,711 | 1,426 | 94.43 / 94.41 |
| | | | HeartPy | 44,606 | – | 34.10 |
| | | | Pipeline of this study | 95,711 | 1,475 | 84.05 |
| PhysioNet, finger | 66 | 540.6 | Elgendi et al. | 44,875 | 269 | 98.56 / 98.55 |
| | | | MSPTDfast v2 | 44,340 | 258 | 96.98 / 96.97 |
| | | | HeartPy | 41,600 | – | 86.22 |
| | | | Pipeline of this study | 44,855 | 269 | 98.50 |

**Table S16. Effect of the peak refinement on beat matching and on pulse morphology.** F1 score of matching to ECG beats within $\pm 150$ ms (participants weighted equally) and mean absolute error against the reviewed landmarks of the PhysioNet pulses in which the peak moved, before and after refinement. Confidence intervals are from 20,000 paired bootstrap resamples of participants. pp, percentage points; a.u., arbitrary units.

| Measure | Detector | Sample | Before | After | Change (95% CI) |
| --- | --- | --- | ---: | ---: | --- |
| F1 of beat matching, WESAD (%) | Elgendi et al. | 15 participants, 787 windows | 70.71 | 71.39 | +0.68 (+0.36 to +1.02) |
| F1 of beat matching, WESAD (%) | MSPTDfast v2 | 15 participants, 787 windows | 75.15 | 75.77 | +0.63 (+0.34 to +0.93) |
| F1 of beat matching, PhysioNet (%) | Elgendi et al. | 22 participants, 861 windows | 91.93 | 92.33 | +0.39 (+0.13 to +0.85) |
| F1 of beat matching, PhysioNet (%) | MSPTDfast v2 | 22 participants, 861 windows | 91.36 | 91.75 | +0.39 (+0.13 to +0.83) |
| Error of rise and fall time (ms) | Elgendi et al. | 23 pulses, 16 participants | 191.3 | 38.4 | −152.9 (−185.1 to −105.0) |
| Error of rise and fall time (ms) | MSPTDfast v2 | 22 pulses, 16 participants | 189.9 | 28.3 | −161.6 (−183.8 to −134.8) |
| Error of width at half height (ms) | Elgendi et al. | 23 pulses, 16 participants | 15.09 | 7.90 | −7.19 (−13.13 to −0.01) |
| Error of width at half height (ms) | MSPTDfast v2 | 22 pulses, 16 participants | 15.10 | 5.79 | −9.30 (−13.51 to −5.55) |
| Error of pulse amplitude, AC (a.u.) | Elgendi et al. | 23 pulses, 16 participants | 10.08 | 6.79 | −3.29 (−7.41 to +2.51) |
| Error of pulse amplitude, AC (a.u.) | MSPTDfast v2 | 22 pulses, 16 participants | 10.07 | 4.72 | −5.35 (−7.64 to −3.29) |
| Error of AC/DC (pp) | Elgendi et al. | 23 pulses, 16 participants | 0.250 | 0.174 | −0.075 (−0.185 to +0.086) |
| Error of AC/DC (pp) | MSPTDfast v2 | 22 pulses, 16 participants | 0.250 | 0.115 | −0.135 (−0.190 to −0.084) |

### S10 Source data and code

The source data archive that accompanies the submission holds, for each main-text and supplementary figure and table, the plotted or tabulated values as CSV files, with participants coded P01 to P13 in the file names and in the files, together with a script that verifies the tabulated statistics from these files. The values from the Edge Impulse project (Tables S3 and S5), the calibration readings of Section S1, the stress ratings, the counts of the SCR detector comparison and the tables of the peak-refinement benchmark are included. Raw sensor recordings and the analysis code are available from the corresponding author on reasonable request.

### Supplementary Video 1

**Supplementary Video 1. Narrated overview of the platform and the pilot study.** Separate file `Supp_Video_1.mp4` (MP4 container with H.264 video and AAC audio, 1920 by 1080 pixels, 30 frames per second, 73 s). The video shows, in this order: the problem, in the layout of the table-of-contents graphic, with the answers of the participant of main-text Fig. 5 in the high-difficulty task (3 of 10 correct) and the cohort values of the two tasks; the two boards of main-text Fig. 2a with a measured EDA excerpt of 160 s and a PPG excerpt of 8 s; the classifier of main-text Fig. 1b with 200 s of class probabilities from one high-difficulty recording; the recording of main-text Fig. 5b with the answers, EDA, pulse rate and scratch-work probability; and the comparison of the two tasks with the values of main-text Fig. 6 (tonic EDA and pulse rate against rest, perceived stress, mental effort and scratch work). The drawings are the schematic illustrations of main-text Fig. 1.
